# Vortex-Strings organize the spatial coherence of orientation preference across cortical layers

**DOI:** 10.64898/2026.11.27.769707

**Authors:** Licheng Zou, Joscha Liedtke, Fred Wolf

## Abstract

In cerebral cortex, neuronal circuits are organized in 2-dimensional maps within cortical layers and perpendicular to them in local cortical columns. In primate and carnivore visual cortex, upper layer orientation selective neurons are organized in space by an irregular array of orientation singularities, called pinwheel centers. Across the 3-dimensional cortical tissue, these pinwheel centers are 2D starting points of 3D vortex strings. If neuronal feature selectivity across cortical layers was correlated perfectly, these vortex strings would form straight lines, perpendicular to cortical layers, and span the volume between pial surface and white matter with minimal path length. However, the precise correlation structure of feature selectivity in primate and carnivore cortex remains unknown and might change with development and visual experience. In addition, it has been thoroughly established, that within visual cortical columns correlations can decay to near zero over microscopic distances, as prominently in rodent visual cortex. Here we mathematically examine the predicted structure of orientation vortex strings if correlations across cortical layers are not perfect. Using a theory originally developed to predict how cosmic strings organize the large-scale organization of matter in the universe, we demonstrate that already mild deviations from perfect intra-column correlation are predicting string bending and topological reconnection. We characterize the transition away from straight columns and strings by analytically calculating average path length and topological reconnection rate as a function of intra-layer and across-layer correlations. The topological reconnection rate quantifies the appearance of unconventional functional columns with distinct preferences of upper vs. lower layer neurons. While layer-dependent columnar correlations increase string length and reconnection rate, a near absence of orientation selectivity in middle layers, as in macaque and tree shrew visual cortex, leaves them in general unaffected. Spatial tuning drift, resulting from non-perfect columnar correlations, is found to exhibit super-diffusive statistics and is locally focused near sites of string reconnection. Using the theory of cortical vortex strings, we show that the data volume needed to conclusively test string reconnection and non-conventional columns experimentally is intriguingly low. Our results suggest that cortical functional architecture may exhibit systematic differences in the columnar dimension within and between primate and carnivore species.

## I. INTRODUCTION

Complex three-dimensional spatiotemporal patterns are ubiquitous across physical, chemical, and biological systems. Examples range from topological line defects generated during symmetry-breaking phase transitions in the early universe, such as cosmic strings associated with Higgs-like fields [1], to oscillatory wave propagation in the Belousov–Zhabotinsky reaction [2], and scroll-wave dynamics in cardiac tissues underlying cardiac arrhythmia [3]. In many such systems, symmetry principles and conservation laws impose strong constraints on admissible spatial organizations, restricting the possible ensemble patterns irrespective of their underlying microscopic complexity. The cerebral cortex exemplifies a particularly intricate realization of this general phenomenon. Neural interactions unfold within a highly anisotropic 3D tissue architecture spanning multiple cortical layers and areas [4], yet theoretical descriptions often reduce cortical organizations to effectively 2D layouts [5]. Whether such dimensional reduction is justified, and under which statistical principles genuinely 3D functional architectures emerge, remains poorly understood.

This obscurity becomes especially acute in the context of primary visual cortex, whose dominant theoretical framework rests on the cortical column hypothesis, according to which hypercolumn constitutes the elementary unit of sensory computation [6, 7]. Under this assumption, neurons within a hypercolumn exhibit minimal variation in receptive-field preferences, thus justifying a two-dimensional description of cortical architecture. Indeed, 2D projections reveal remarkably universal singularity geometries in the visual cortex across higher mammals [8], recently interpreted as the signature of an evolutionarily optimized layout [9].

Nonetheless, the apparent common design of two-dimensional organization presupposes laminar homogeneity. If columnar invariance were exact, variation along the cortical depth would be negligible and the third dimension thus dynamically invariant. However, accumulating evidence has been contradicting this assumption. Depth-resolved imaging revealed a systematic deviation from strict columnar organization in the cat visual cortex [10, 11]. Physiological studies further reported that neurons in layer 4C can be weakly selective or even unselective for orientation in macaques [12–14] and tree shrews [15]. Anatomically, layer 4 is the main recipient of feedforward thalamic input; layer 2/3 relay information to higher cortical areas; layer 5 receives top-down feedback input and provides the principal output to subcortical targets; and layer 6 sends corticothalamic feedback to the thalamus. Neurons in different layers thus serve distinct functions and meanwhile exhibit different layer-specific morphologies, implying depth-dependent circuit constraints [4, 16]. From a dynamical perspective, orientation selectivity arises predominantly via intracortical projections of layer 4 neurons in macaques [17], whereas in cats it is largely driven by thalamocortical inputs [18]. As another thalamus-driven visual system, rodent V1 hosts neurons performing orientation detection nearly independently and processing the entire spectrum of stimulus orientations in the same local circuit [19]. These in-depth functional divergence become even more striking in the context of development. Precursor cells giving rise to the visual cortex originate from distinct embryonic regions: telencephalon in macaques and diencephalon in cats [20, 21]. Such divergent developmental pathways suggest that laminar circuit architectures, and hence the governing organizational principles, should not be conserved across species.

Taken together, these observations expose a fundamental ambiguity in current theories of cortical organization. Existing descriptions are largely constrained by surface statistics and therefore remain insensitive to potentially substantial variability along cortical depth. Consequently, radically different 3D architectures may generate nearly indistinguishable 2D surface layouts. This motivates a statistical description of orientation field topology and its developmental constraints in an abstract morphospace of conceivable 3D architectures: matching the large inter-individual variability exhibited by visual cortical organization, each point in this morphospace is formed by an entire ensemble of potential 3D functional orientation architectures. Any such description, however, inevitably operates under incomplete information: experimentally accessible quantities are limited to low-order correlation statistics and singularity densities [8]. Given only these constraints, the probability functional governing orientation fields cannot be uniquely specified without introducing additional assumptions. The maximum entropy principle provides the unique distribution that is consistent with the imposed statistical constraints while remaining otherwise minimally structured [22, 23] — an approach that has recently proven its predictive power by capturing the full statistics of hippocampal place fields across species and dimensionalities [24]. It therefore yields the least biased statistical ensemble compatible with known observables, making it a natural starting point for a three-dimensional theory of the neocortex.

Hereby we develop a maximum entropy theory of a 3D paradigmatic process in cortical development: the formation of visual orientation vortex strings and their associated string motifs. We demonstrate analytically that even small deviations from an exact columnar organization generate non-trivial 3D functional structures. In particular, the theory predicts that (i) topological vortex strings are generally curved rather than vertically aligned, (ii) non-vanishing cortical distortion inevitably induces U-motifs that reconnect otherwise separate vortex strings, and (iii) horizontal cortical locations exhibit massive amounts of tuning drift along depth. The magnitude of this drift is not uniform but depends sensitively on neuronal positions relative to nearby pinwheel singularities. By introducing an explicit columnar dimension, our framework extends classical maximum entropy models [25, 26] and establishes a minimal statistical theory of three-dimensional functional architectures in the visual cortex.

## II. MAXIMUM ENTROPY MODELS CAPTURE UNIVERSAL FEATURES OF CORTICAL ORIENTATION FIELDS

The spatial arrangement of orientation selectivity in three-dimensional geometries can be completely characterized by a complex orientation field Ψ(*x*) = *S*(**x**)*e*^2*iϑ*(**x**)^, representing the preferred orientation *ϑ*(**x**) of a neuron at the cortical position **x** = (*x, y, z*)^*T*^ , together with its orientation selectivity *S*(**x**). In the following, the real and the imaginary part of the complex field will be denoted by *ξ*(**x**) and *η*(**x**), respectively.

Experimentally observed patterns of orientation domains exhibit a substantial degree of inter-individual variability in their spatial layout. Nevertheless they share many quantitative and qualitative layout characteristics, such as the typical spacing of neighboring iso-orientation domains and the existence and spatial density of pinwheel singularities [8]. To represent their structured diversity, it is natural to treat individual orientation domain selectivity patterns Ψ(**x**) as samples of an underlying statistical ensemble represented by its probability functional *P* [Ψ]. For regular probability functionals *P* [Ψ] can in principle be defined by their moment functions

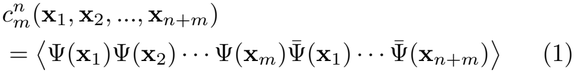

or cumulants, where ⟨.⟩ represents the ensemble average. Least structured ensembles are given by maximum entropy models consistent with the most basic, low order moment functions of first and second moments. These are Gaussian and their individual samples Gaussian random fields.

Besides being formally parsimonious, such Gaussian maximum entropy ensembles provide a framework to assess quantitatively universal features of entire classes of mechanistic models for the neural circuits and processes underlying the emergence of orientation selectivity at the cortical stage of the visual pathway. To illustrate this we start by discussing two diametrically opposed mechanistic models for the emergence of orientation selectivity that generate the same type of predicted ensembles. One prominent type of mechanistic models for the emergence of cortical orientation selectivity are random wiring models based on the assumption that the spatial arrangement of orientation preferences emerges from a sparse random feedforward projection given the geometry of retinal ganglion cell mosaics [27, 28]. A qualitatively distinct type of theory is based on the assumption that the spatial arrangement of orientation preferences emerges by spontaneous symmetry breaking at the onset of a dynamical self-organization process of cortical circuitry [29] [Fig. 1].

**FIG. 1.**
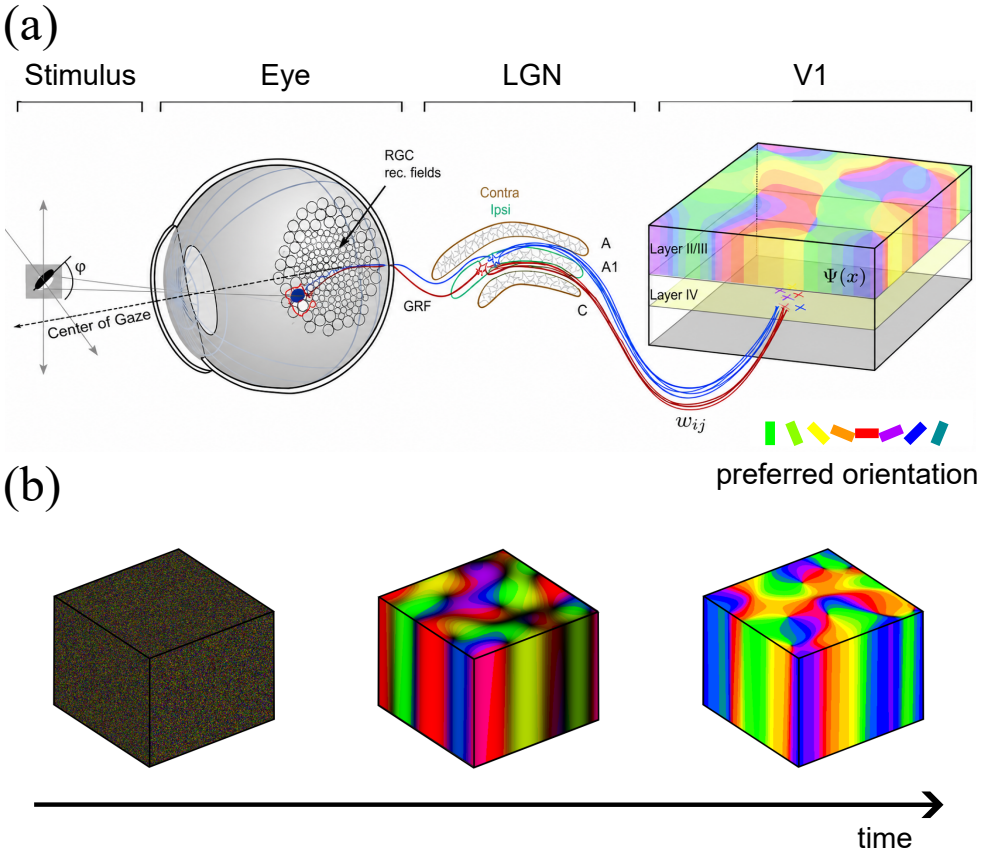
Mechanisms generating ensembles of orientation domains. (a) Schematic illustration of the visual pathway in a cat. In a random wiring scheme the ensemble of orientation selectivity in V1 has maximal entropy. Adapted from [27]. (b) Orientation domains produced by a Turing-type instability. If dynamics are frozen in the linear regime, the ensemble of orientation selectivity has maximal entropy.

### A. Orientation fields seeded by random wiring

The random wiring regime favors a feedforward type of orientation field emergence. Here the receptive field of a retinal ganglion cell at a position **x**_*j*_ = (*x*_*j*_, *y*_*j*_)^*T*^ in the retinal space can be modeled by a radially symmetric function *f*

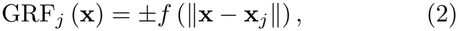

with a global maximum of *f* at the origin. This function is weighted by a plus or minus for ON or OFF center retinal ganglion cells, respectively. A shape used for the retinal ganglion cell receptive field is a Gaussian function

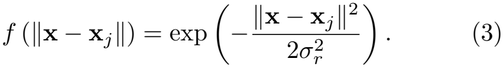

The receptive field of a visual cortical neuron at position **y** can be obtained by pooling over several retinal ganglion cell receptive fields

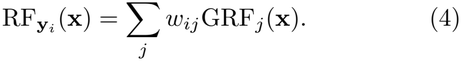

For a stimulus of oriented bars with the wave vector **k** the response is given by the Fourier transformation

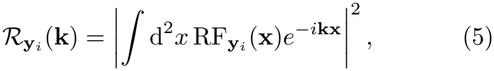

and we show in the Supplementary Material Sec. II that, under biologically plausible conditions, 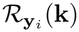 follows Gaussian statistics.

In the random wiring scheme, orientation domains can be obtained by

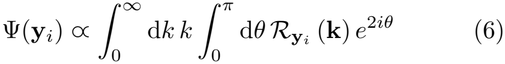

as the average response to oriented bars with wave vector **k** = *k*(cos *θ*, sin *θ*)^*T*^ . Since the integral over different orientations of the stimulus is a linear operator and sums over Gaussian distributed variables, the orientation field Ψ(**y**) is a Gaussian random field in the limit of continuous space, i.e. the ensemble is described by the first and second non-vanishing cumulants. If the distance distribution of RGC positions is translation invariant and radially symmetric, the mean of the orientation domains vanishes ⟨ Ψ(**y**) = 0⟩ . Furthermore, the 2-point correlation becomes rotation and translation invariant 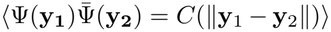. Three-dimensional models can be obtained by assuming visual inputs identical or similar to those of V1 neurons along a vertical tract.

### B. Orientation fields generated by spontaneous symmetry breaking

In this section, we will show that for a large class of 3D dynamic orientation domain models, the transient from an orientation unselective to selective state can be described by a Gaussian random field, as already proposed for two-dimensional models [25, 26].

The dynamics of a three-dimensional orientation field Ψ(**x**, *t*) can be represented by

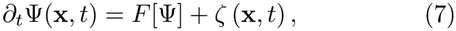

where *F* denotes a nonlinear operator and *ζ*(**x**, *t*) spatiotemporal noise fluctuations. The dynamics Eq. (7) can be characterized by symmetry conditions, with the operator *F* [Ψ] equivariant under translations 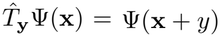 and rotations 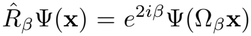 with the rotation matrix Ω_*β*_ [26]. These symmetries imply an unselective stationary orientation field Ψ(**x**) = 0 in the absence of noise, and suggest a first order linear approximation in the vicinity of a small amplitude random initial state Ψ(**x, 0**) = Ψ_0_(**x**) by

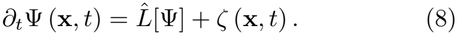

Where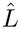 is a linear operator. This approximation is valid for time scales in which the dynamics are dominated by the linear operator. For the sake of clarity, we assume that the linear operator 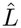 is translation invariant and separable in horizontal and columnar directions, i.e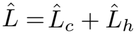.

The phenomenological emergence of orientation fields can be specified by the eigenspectrum of 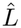. In order to gain isotropic orientation fields with a typical scale Λ in horizontal layers, the horizontal eigenspectrum *µ*_*h*_ of the linear operator 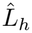 must satisfy two conditions. First, it must be rotation invariant, *µ*_*h*_(**k**) = *µ*_*h*_(*k*) with *k* = ∥ (*k*_*x*_, *k*_*y*_)^*T*^∥ . Second, it must be positive on an interval [*k*_*l*_, *k*_*r*_] and attain its maximum at *k*_0_ = 2*π/*Λ [30]. Columnar organization is achieved by requiring the columnar eigenspectrum of *µ*_*c*_(*k*_*z*_) to be positive in a region around the origin 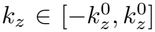. A specific model example with these eigenspectra is a Mexican-hat interaction 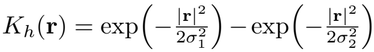 in the horizontal layer, and a Gaussian interaction 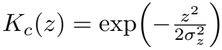 in the columnar direction

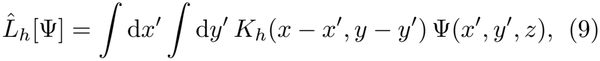

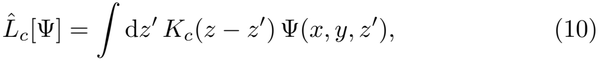

with the interaction ranges *σ*_1_ *< σ*_2_ and *σ*_*z*_.

In the linear regime, the orientation field dynamics can be solved by Green’s functions. Due to the translational symmetry of the linear operator, the Green’s function is a convolution operator that separates to *G*(**x**, *t*) = *G*_*h*_(*r, t*)*G*_*c*_(*z, t*) with

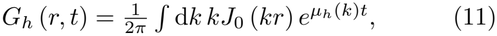

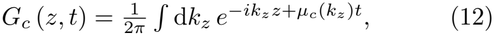

with the horizontal radial coordinate 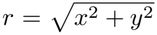 and *J*_0_ denoting the Bessel function of first kind. The characteristic timescale of the dynamics is the fastest growth rate and given by

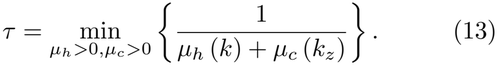

The time-dependent orientation field is then solved by

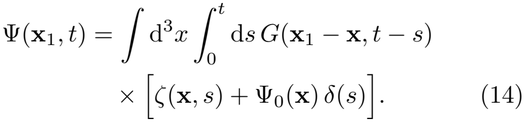

Therefore, the field Ψ(**x**.*t*) is an integral over a number of random variables. When this integral consists of a large number of independent terms then the central limit theorem gives the conditions under which of statistical properties of Ψ(**x**, *t*) are Gaussian, even if Ψ_0_(**x**) and *ζ*(**x**, *s*) are not Gaussian. To make this more explicit, we assume that the correlation functions of the noise can be approximated by

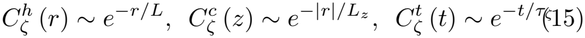

and of the random initial field by

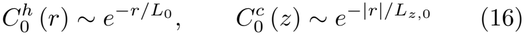

Thus, the orientation field is composed of many independent random components if the orientation field is mainly composed of: (i) temporal noise for 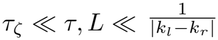 or 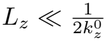, and (ii) the random initial field for 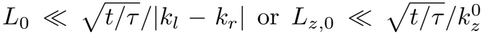 , as already established for the two-dimensional case [26]. Due to the central limit theorem, the field Ψ(**x**) is a Gaussian random field in these parameter regimes, i.e. the ensemble is described by the first and second non-vanishing cumulants. The first condition is biologically plausible by noting that the afferent activity patterns can be correlated over time spans of a few hundred milliseconds, whereas the layout of orientation domains is formed on the timescale of hours to days. In this case, the contribution of the noise fluctuations is likely to be large, which results in the statistical properties of Ψ(**x**, *t*) being a Gaussian distribution.

In summary, both random-wiring as well as spontaneous symmetry breaking irrespective of the detailed underlying model assumptions will generically generate ensembles of Gaussian random fields.

## III. SYMMETRY-CONSTRAINED ENSEMBLES OF 3D ORIENTATION FIELDS

Whether constructed phenomenologically by a maximum entropy approach or from a mechanistic model, the resulting ensembles can be assumed to obey symmetry properties. In the case of mechanistic models these will be inherited from the symmetry properties of the underlying model. In a phenomenological approach they represent uniformity assumptions on the cortical tissue. For instance, there are no special locations or directions within a given layer of V1.

In the following we employ a generic and widely used set of symmetry properties of models for the generation of 2D cortical functional architecture. These include the classical symmetries of models describing the organization of specificities within a cortical layer. These are invariance under 2D translations 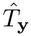, the 2D rotations 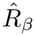.

In addition, the assumption that there is no statistically predominant preferred orientation can be incorporated by the invariance of the ensemble under uniform shifts of preferred orientation by an angle *ϕ*

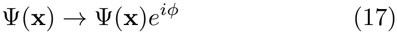

Due to this shift-symmetry the first and one of the second moments vanish

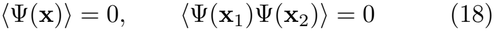

The remaining second covariance function can be rewritten using identities implied by the vanishing second moment

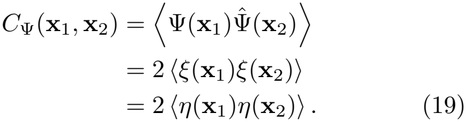

To generalize to 3D functional architecture, we assume that the covariance function in 3D can composed in horizontal and (vertical) columnar factors

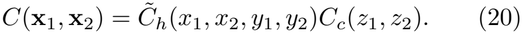

which further simplifies to

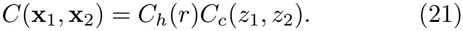

based on horizontal translation and rotation invariance, where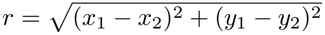.

In the vertical, columnar dimension cortical tissue is organized into functionally and anatomically distinct layers. Thus the columnar covariance function *C*_*c*_ (*z*_1_, *z*_2_) must be assumed to be an explicitly 2-point covariance function in general rather than just on vertical distance, |*z*_1_ −*z*_2_| , i.e. there is no translation symmetry in the vertical direction. Note that to be admissible as candidate covariance functions the corresponding must be symmetric and semi-definite.

## IV. ANALYTICALLY TRACTABLE FAMILY OF 3D ENSEMBLES

For concreteness, we next define an analytically tractable class of 3D covariance functions to explore the topology and geometry of sample functional architectures. We will use this to explore the geometry and topology of sample functional architectures and directly calculate and examine their characteristic properties.

In the horizontal layer, a phenomenological orientation domain model defined by a typical scale Λ= 2*π/k*_0_ ≜ 2*π* and a measure of power-spectral density width ∼ 1*/β* is used [31]. Unless otherwise specified, we set *β* = 10 throughout the manuscript. The correlation function in real and Fourier space is defined by

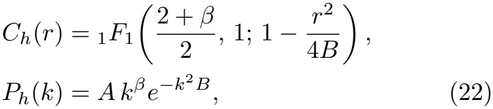

respectively, see Fig. 2a-b with three synthesized examples shown in Fig. 2c. The normalization constants read

**FIG. 2.**
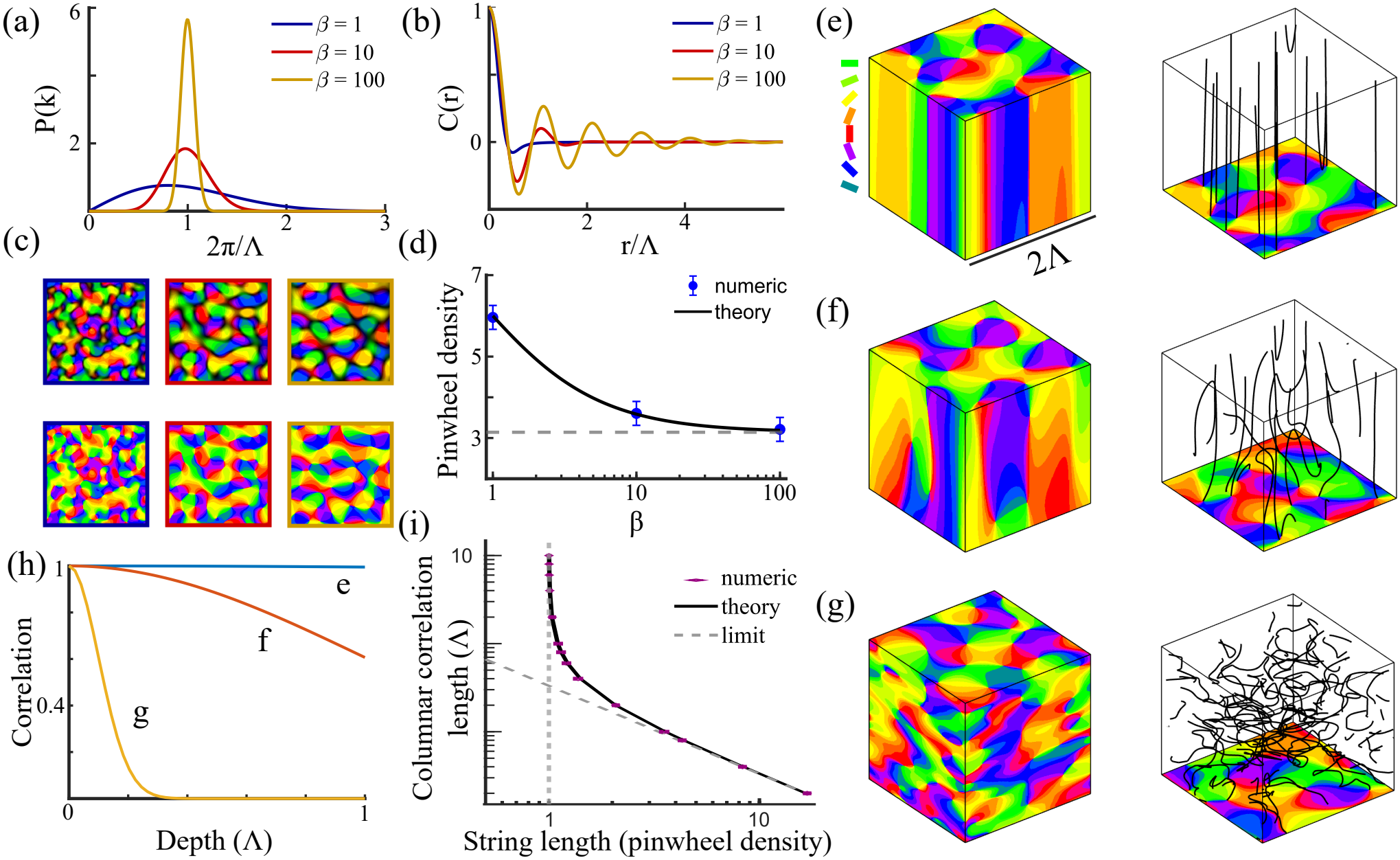
Vortex strings and orientation domains in three-dimensional geometries with finite columnar correlation length. (a) Spectral density function *P*_*h*_(*k*) from Eq. (22) is depicted, showing that the parameter *β* tunes the power-spectral density (PSD) widths, while retaining the typical scale Λ. (b) Correlation function *C*_*h*_(*r*) is shown for different PSD widths *∼* 1*/β*. (c) Synthesized example horizontal orientation domains from the correlation function in (a-b) for different PSD widths. Top row: polar maps including both orientation phase and amplitude modulation. Bottom row: phase maps. (d) The analytically derived pinwheel density 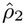 from Eq. (24) for this orientation domain model, validated numerically from examples in panel c. (e-g) Left: Synthesized example orientation domains with finite horizontal typical scale Λ, cortical thickness 1.6Λ and varying finite columnar correlation lengths of *λ* = 10Λ, *λ* = Λ and *λ* = 0.1Λ, respectively. Right: vortex strings from left orientation domain examples. vortex strings typically penetrate the entire cortex for large columnar correlation lengths (*λ* = 10Λ) and increase to bend with declining columnar correlation length (*λ* = Λ, *λ* = 0.1Λ). (h) Columnar correlation functions *C*_*c*_(*z*) from Eq. (25) for synthesized orientation domain examples of (e)-(g). (i) Vortex string density, or average string length, in units of pinwheel density versus columnar correlation length in units of Λ (solid black line: theory from Eq. (31), diamonds: measured vortex string length of synthesized example orientation domains, dashed gray lines: analytical limits, see main text).

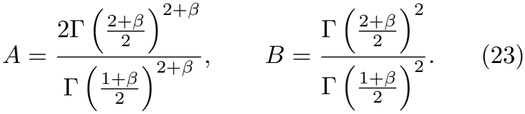

The pinwheel density per typical scale area for the horizontal domain is shown in Fig. 2d and given by the formula

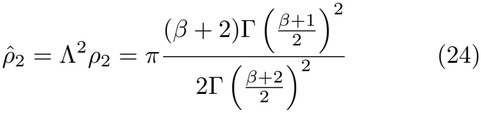

For simplicity, and to explore generic effects, we first use the columnar correlation function

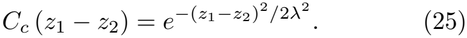

that only depends on vertical distance. This is the simplest choice to examine the fundamental effects of relaxing a rigid organization by functional columns, through a finite columnar correlation length *λ* (Fig. 2h). Later we will relax this assumption by introducing different types of layer dependencies, breaking translation symmetry in the columnar direction.

Fig. 2e-g give the overall structure of 3D functional organization in samples from ensembles of fixed horizontal but variable columnar correlation structure. The main qualitative effects of a finite columnar correlation length are illustrated by tracking corresponding samples parametrically. Illustrated are 3D orientation domains and their embedded vortex strings. For large columnar correlation length, orientation preference is organized in rigid functional columns and vortex strings form straight lines spanning the entire cortical depth from top to bottom layers (Fig. 2e). Already for correlation length on the order of the total cortical depth, substantial deviation from this strict pattern emerge. In particular, iso-orientation domains spanning the entire cortical depth exhibit curved geometry and some iso-orientation domains fail to span the cortical depth. This corresponds to vortex strings starting to exhibit oblique and curved paths across all layers, called I-motifs in the following. Qualitatively distinct from the topology of the rigid case, some vortex strings reconnect across cortical depth to form U-motifs or even closed vortex-string loops (Fig. 2f). For columnar correlation lengths of only a fraction of total cortical depth, the majority of vortex strings from a turbulent tangle of closed loops and most orientation domains fail to span all layers (Fig. 2g).

## V. THE TRANSITION FROM RIGID FUNCTIONAL COLUMNS TO VORTEX STRING TURBULENCE

Previous studies focusing on two dimensions established that the pinwheel density *ρ*_2_ of isotropic orientation domain with a typical scale Λ is bounded from below by *ρ*_2_ Λ^2^ ≥ *π* [25]. This universal singularity statistics has been widely validated in optical imaging data across the mammalian kingdom [8, 9]. However, Fig. 2e-g demonstrated that the singularity topologies vary significantly when generalizing into three dimensions, namely, vortex strings distort and further form into U-motifs upon decreasing the columnar correlation length.

In order to understand the precise relationships between columnar orientation profiles and correlation length, in the following we provide exact formulas for characterizing singularity topologies with a third dimension.

### A. Volume density of vortex string length

The vortex string density of orientation fields Ψ(**x**) = *ξ*(**x**) + *iη*(**x**) with a columnar dimension can be calculated analytically for Gaussian random fields. The average path length of a vortex string per unit volume is given by

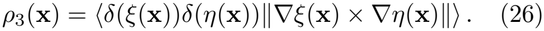

In general, plugging the covariance matrix into the probability distribution of

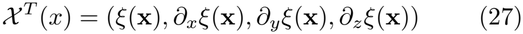

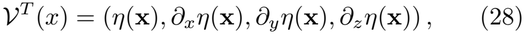

and evaluating the integral of the vortex string density over *ξ*(**x**), *η*(**x**), and the radial parts of the Gaussian distribution leads to

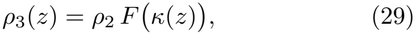

that depends on the single dimensionless parameter (see Sec. III in the Supplemental Material)

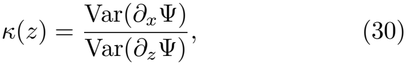

where

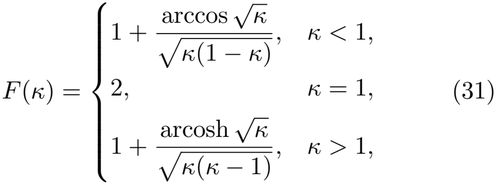

For isotropic ensembles, where *κ*(*z*) = 1, the vortex string density is constant, *ρ*_3_ = 2*ρ*_2_. For short columnar correlation lengths *κ*(*z*) ≪ 1, the vortex string density scales as 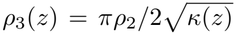 . A lower bound for the vortex string density is given by the pinwheel density *ρ*_3_(*z*) ≥ *ρ*_2_ and is reached for long columnar correlation length *κ*(*z*) ≫ 1, see Fig. 2i.

Besides the columnar profile, *κ*(*z*) also depends explicitly on the horizontal covariance function *C*_*h*_, governed by the power-spectral density (PSD) width, 1*/β*.

Decreasing *β* broadens the PSD, increasing the irregularity of the orientation field thus the pinwheel density (Eq. (24); Fig. 2c-d). At a fixed *λ*, this also leads to a higher volume density of string length (Fig. 3a-b). However, when normalized by the pinwheel density, the string length per pinwheel decreases with increasing PSD width (Fig. 3c). This counterintuitive behavior suggests that the increased number of pinwheels distributes the overall orientation turnover along cortical depth across more strings, reducing each the associated string length.

**FIG. 3.**
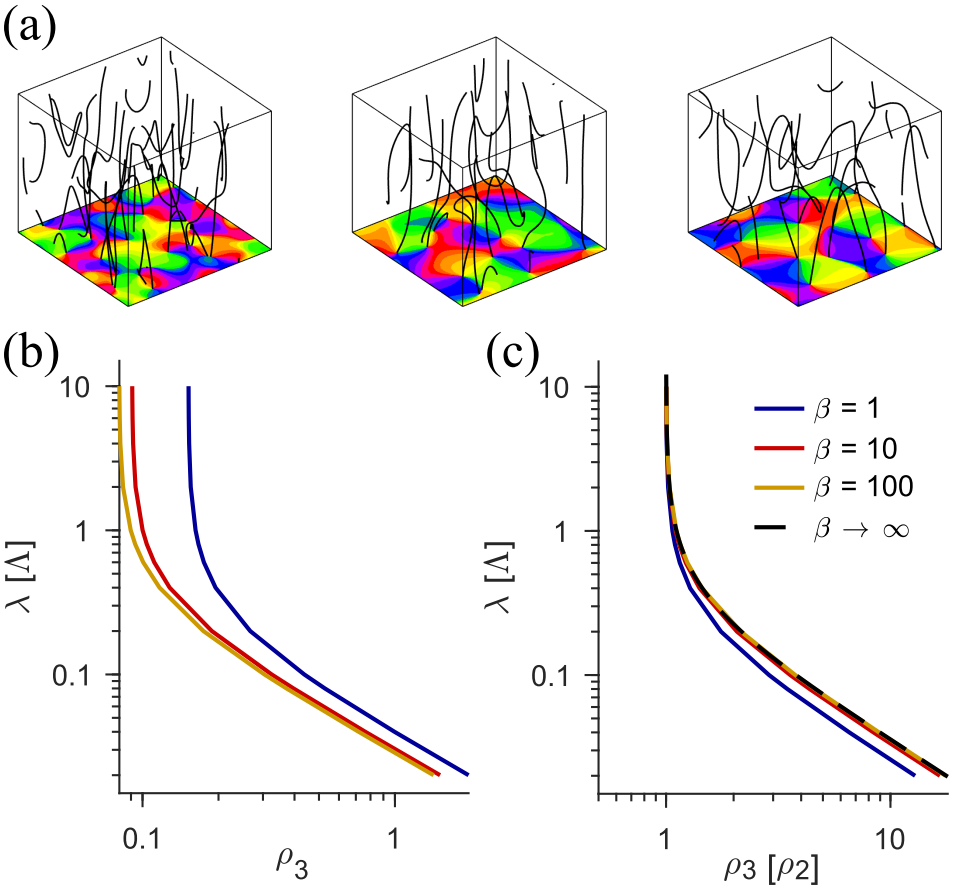
Horizontal irregularity impacts the string geometry. (a) Synthesized examples of orientation domains with a fixed columnar correlation length of *λ* = Λ and varying PSD widths corresponding to *β* = 1, 10, and 100 (left to right). (b) Average string length with varying PSD widths. (c) Average string length with varying PSD widths in units of pinwheel density. When *β → ∞*, the curve follows Eq. (34).

In the limit *β*→ ∞ , the horizontal correlation function becomes *C*_*h*_(*r*) = *J*_0_(*k*_0_*r*), and 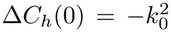. Hence 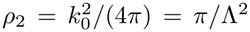, and the string density only depends on the columnar correlation,

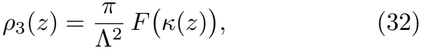

For a stationary Gaussian columnar correlation as in our case, this reduces to

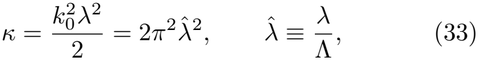

and

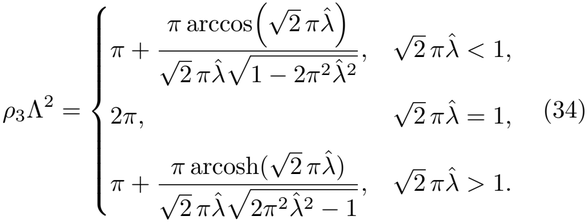

The isotropic point *κ* = 1 corresponds to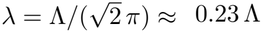 . For *λ* ≫ Λ, *ρ*_3_ → *π/*Λ^2^, whereas for *λ* ≪ Λ, 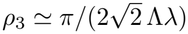, see Fig. 3c.

### B. Pseudo-dynamics of pinwheel centers quantifies the generation of topological string motifs

To characterize the level of columnar distortion in vivo, U-motif statistics is more informative than string length. A U-motif emerges from a topological reconnection event, in which two horizontal pinwheels of opposite topological charges [Fig. 4a] annihilate into each other, or are created from a pinwheel-free subregion [Fig. 4b]. Because pinwheels are created and annihilated in pairs, the total number of pinwheels maintains its parity along the columnar dimension [Fig. 4d]. Crucially, the observation of a large proportion of U-motifs in the visual cortex [11] indicates substantial deviations from columnar invariance, structurally consistent with synthesized examples in Fig. 2f-g.

**FIG. 4.**
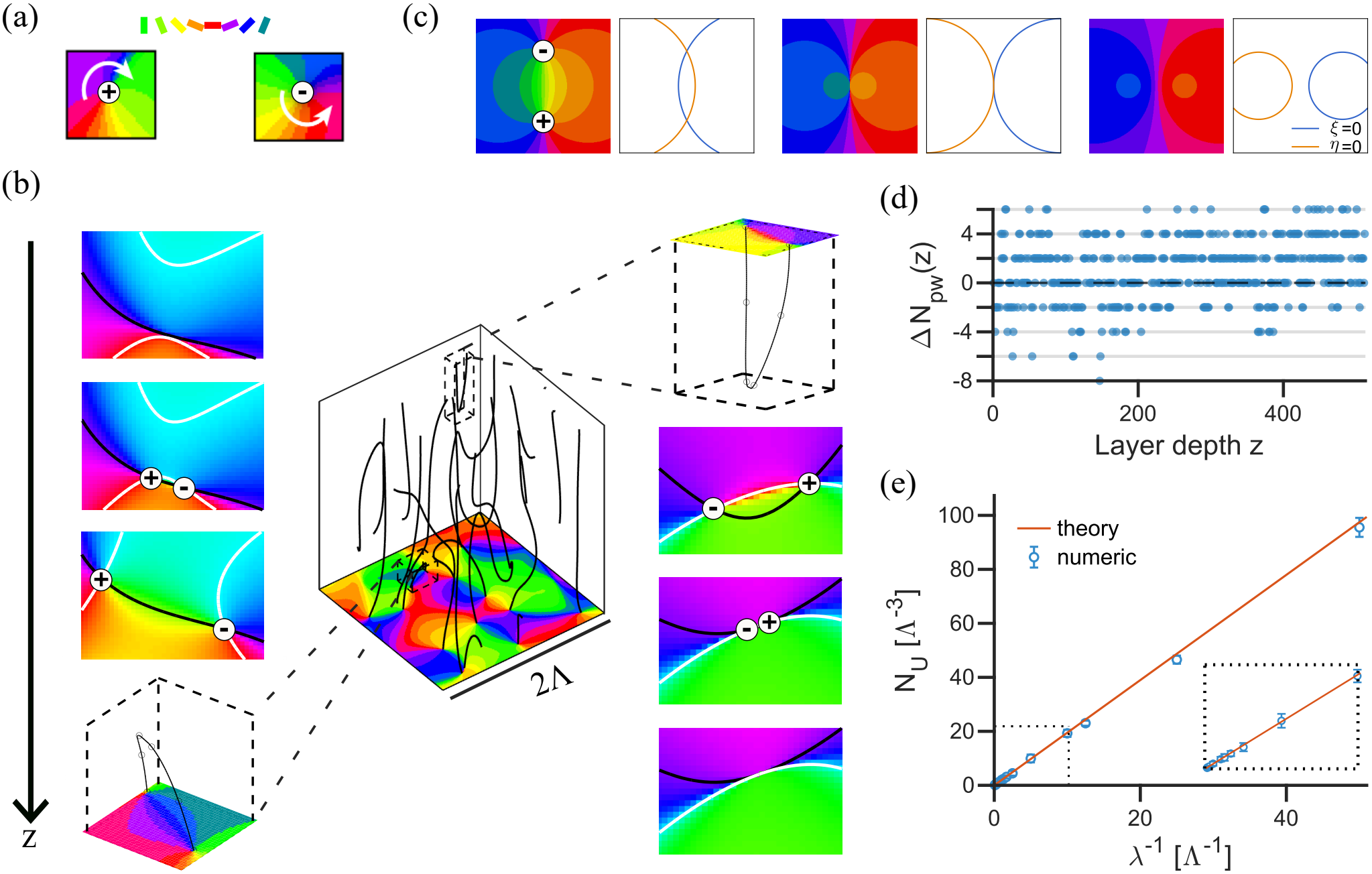
Emergence of U-motifs in three-dimensional orientation fields. (a) Pinwheels of different topological charges, which are surrounded by all orientations in their vicinity. The pinwheel indicated by + (-) changes preferred orientations in a clockwise (counterclockwise) manner. (b) Two example trajectories of U-motif formation within the synthesized example of Fig. 2f. The black and white lines correspond to the contour lines of vanishing real and imaginary amplitude, respectively. Their intersection point define a pinwheel singularity. (c) Normal form of two oppositely charged pinwheels that annihilate/create. Left, separated pinwheels of opposite topological charges are depicted and defined by the intersections of the contour lines of vanishing real and imaginary amplitude. Middle, at the creation/annihilation event, the zero-amplitude contour lines meet in a single point that is equivalent to the gradients of the real and imaginary part to be co-linear. These events are counted by the topological reconnection rate in Eq. (35). Right, pinwheels are annihilated and zero-amplitude contour lines have no intersection. (d) Differences in pinwheel number relative to the first layer of the synthesized example Fig. 2g. Shown is Δ*N*_*pw*_ (*z*) = *N*_*pw*_ (*z*) *− N*_*pw*_ (*z*_0_) as a function of the layer index *z*, where *N*_*pw*_ (*z*) denotes the number of pinwheels in layer *z* and *z*_0_ corresponds to the first layer. (e) Total number of U-motifs per Λ^3^, calculated as *ρ*_*a/c*_ *·*Λ^3^, versus inverse columnar correlation length *λ*^*−*1^ in units of Λ^*−*1^. A linear relationship is predicted by Eq. (37).

Mathematically, at points where horizontal pinwheels create or annihilate, the real and imaginary parts of the orientation field must vanish and their spatial gradients become locally co-linear, see Fig. 4c. These geometric constraints allow the topological reconnection rate, as a function of the columnar correlation length, to be derived within the maximum entropy framework as

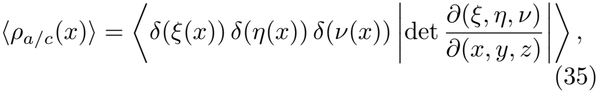

where *ν* = | *∂*_*x*_*ξ ∂*_*y*_*η* −*∂*_*y*_*ξ ∂*_*x*_*η*| quantifies the orthogonality between ∇*ξ*(**x**) and ∇*η*(**x**) in the orientation field, also referred to as topological *vorticity* in a broader context [32]. The number of U-motifs within a volume *V* is *N*_U_ = ∫ _*V*_ *ρ*_*a/c*_(**x**) d ^3^*x*.

For a stationary columnar correlation, the topological reconnection rate can be evaluated exactly as

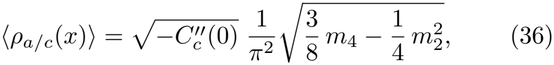

where *m*_2_ = −Δ*C*_*h*_(0)*/C*_*h*_(0) and *m*_4_ = Δ^2^*C*_*h*_(0)*/C*_*h*_(0) (see Sec. III C in the Supplemental Material). In our setup,

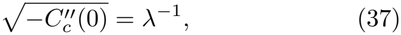

implying that shorter columnar correlation lengths enhance the likelihood of observing U-motifs in depth. More generally, the impact of columnar correlations on horizontal pinwheel events is governed by the near-boundary behavior 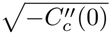, as confirmed by numerical simulations [Fig. 4e].

## VI. LAYER-DEPENDENT COVARIANCE STRUCTURE

So far, we assumed columnar translation invariance for simplicity. However, in vivo recordings reveal pronounced laminar heterogeneity in both functional responses and anatomical circuitry. A viable 3D statistical description must therefore not rely on strict vertical translation invariance. Crucially, the derived 3D descriptors Eqs. (31) and (36) ought to persist upon relaxing the symmetry constraints on *C*_*c*_(*z*_1_, *z*_2_), such that the predicted structures are not artifacts of imposed columnar symmetry but emerge robustly from the underlying statistical framework.

### A. Lack of orientation selectivity in layer 4C neurons

In macaques and tree shrews, it was observed that neurons in V1 layer 4C are weakly or even not orientation selective [12–15]. This motivates us to examine the extreme case of an orientation unselective layer 4C. Hence, we extend the previous model by a variable orientation selectivity profile *σ*(*z*) in the columnar covariance

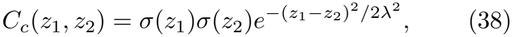

and investigate the limiting-case scenario of a total absence of layer 4C orientation selectivity. The combination of the unselective layer 4C with three different columnar correlation lengths shows an evident difference in orientation domains [Fig. 5a-c] and their columnar covariance [Fig. 5d-f], but a seemingly invariant behavior of the vortex strings. In fact, the average string length (topological reconnection rate) is unaffected by the variable orientation selectivity profile *σ*(*z*)^2^, see Fig. 5g (h).

**FIG. 5.**
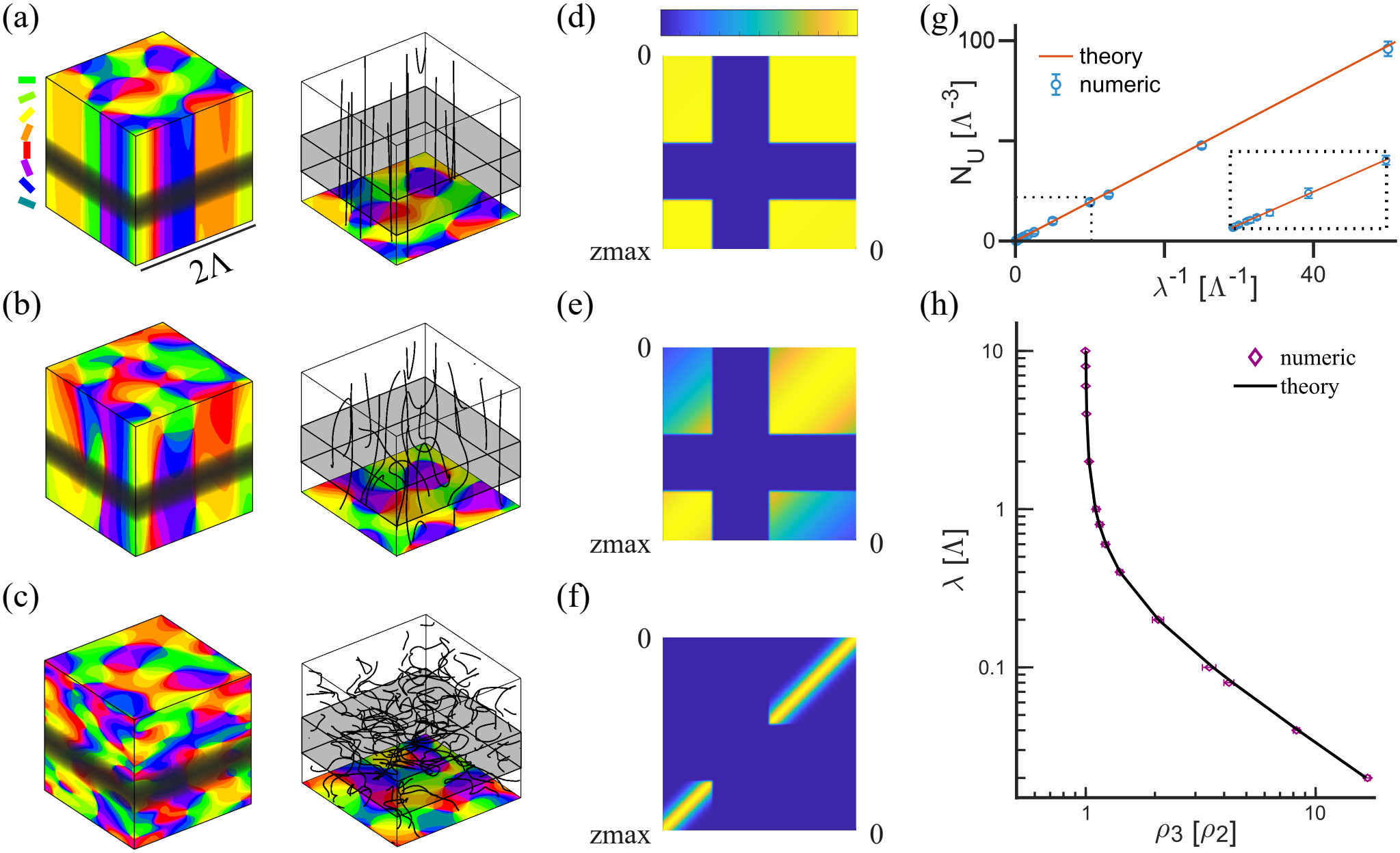
Vortex strings in three-dimensional geometries with finite columnar correlation length and nearly orientation unselective layer 4C. (a)–(c) Synthesized example orientation domains (see Eq. (22) and Eq. (38)) with a nearly unselective layer 4C (dark stripe). Color intensity encodes the local orientation selectivity index on a compressed scale. (d)–(f) Columnar covariance *C*_*c*_(*z*_1_, *z*_2_) of the examples in (a)–(c). Selectivity profile is given by *σ*(*z*) = 1 + (1 + exp(*−* (*z −z*_0_)*/γ*))^*−*1^ *−* (1 +exp(*−* (*z −z*_1_)*/γ*))^*−*1^, *γ* = 0.5 *·*10^*−*2^Λ, *z*_0_ *≈*1.49Λ, *z*_1_ *≈*0.9Λ. (g),(h) The same as Fig. 2i and Fig. 4e but with an unselective layer 4C.

### B. Layer-dependent correlation length

From an anatomical perspective of breaking columnar translational symmetry, neurons residing in distinct cortical layers exhibit pronounced morphological differences. For instance, pyramidal neurons in layer 6 possess substantially longer axonal projections than neurons in superficial layers, implying depth-dependent integration ranges and circuit footprints [16]. Such anatomical heterogeneity suggests that the effective correlation length along the columnar axis may vary across depth rather than remain constant.

To incorporate this biological plausibility, we generalize the columnar covariance by introducing a depth-dependent correlation scale *λ*(*z*) and consider the non-stationary kernel

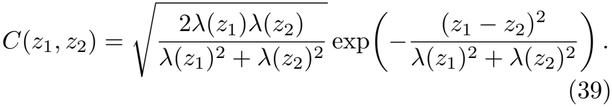

This form corresponds to a Gaussian process with locally varying length scale and can be shown to remain positive definite for arbitrary smooth *λ*(*z*). We investigate the consequences of such laminar heterogeneity by considering

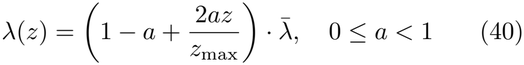

where *a* controls the gradient, and 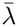 the depth-average columnar correlation length. When *a* = 1*/*2, the synthesized examples [Fig. 6a-c] exhibit already marked changes in local covariance structure [Fig. 6d-f]. Their average vortex string length and number of U-motifs resemble the analytical values but also reveal a slightly upward deviation, see Fig. 6g,h.

**FIG. 6.**
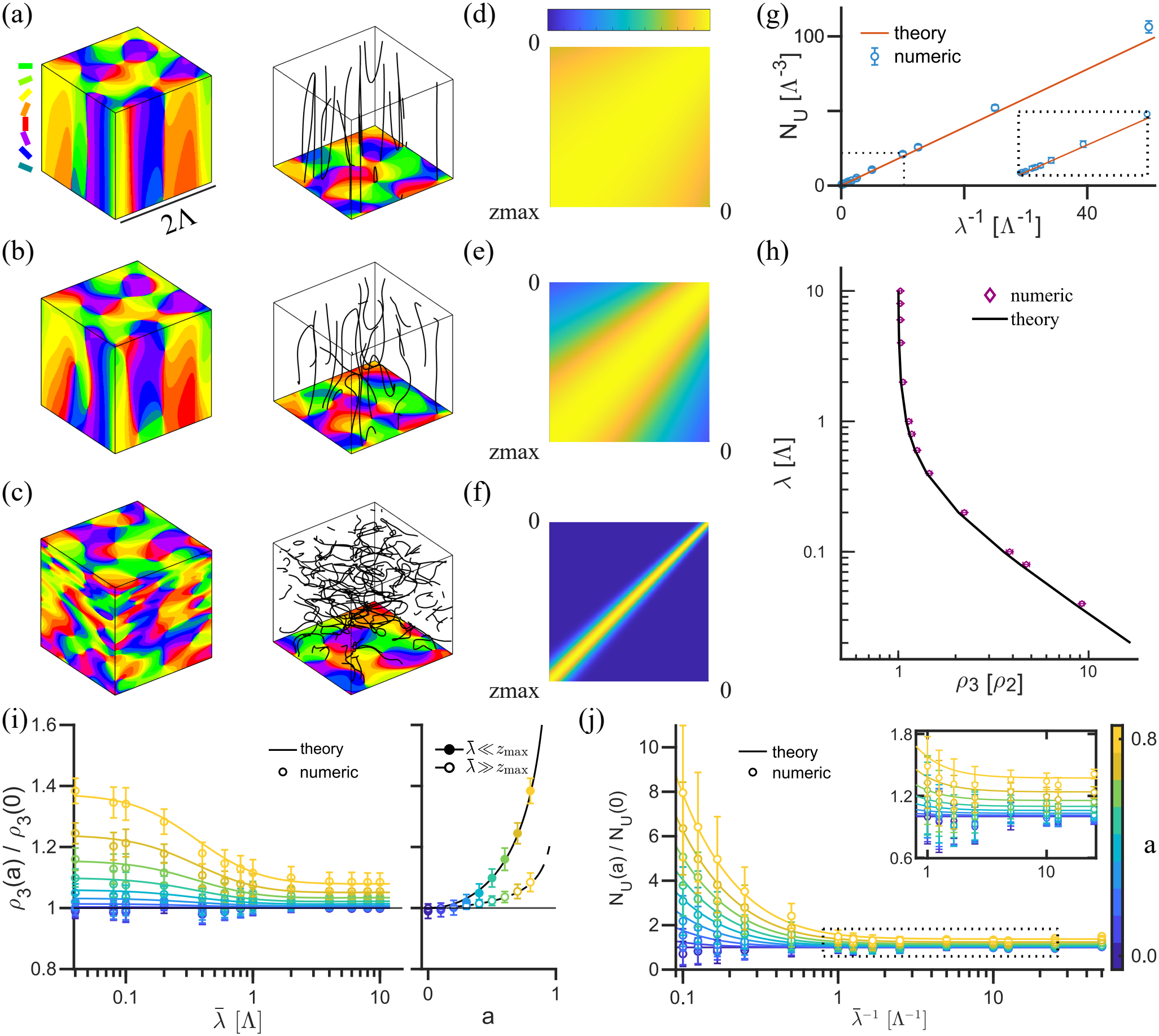
Vortex strings in three-dimensional geometries with depth-dependent columnar correlation length. (a)–(c) Synthesized example orientation domains (see Eq. (22) and Eq. (40); *a* = 1*/*2). (d)–(f) Columnar covariance *C*_*c*_(*z*_1_, *z*_2_) of the examples in (a)–(c). (g),(h) The same as Fig. 2i and Fig. 4e but with depth-dependent columnar covariance for *a* = 1*/*2. (i) Left: ratio of *ρ*_3_ for a depth-dependent correlation length *λ*(*z*) to that for a constant *λ*, for different *a* (color). Right: limits of the ratio versus *a*. For *λ ≪z*_max_, it approaches artanh(*a*)*/a*; for *λ ≫ z*_max_, it saturates at a *λ*-independent plateau (curves). (j) Ratio of *N*_U_ for a depth-dependent correlation length *λ*(*z*) to that for a constant *λ*, for different *a* (color).

We next systematically evaluate the influence of *a* on the pinwheel statistics. Since it only perturbs the columnar covariance *C*_*c*_, the string density *ρ*_3_ follows directly from Eq. (29). Relative to the *z*-translation-invariant case, the string density is enhanced by a factor that approaches artanh(*a*)*/a* for 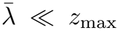 and saturates for 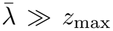 (see Sec. II E in the Supplemental Material) [Fig. 6i].

The topological reconnection rate likewise becomes depth dependent,

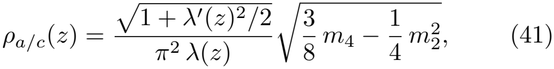

see Sec. III E in the Supplemental Material. Relative to the homogeneous case, the number of U-motifs in the sampled volume is enhanced by a factor *R*_*U*_ that likewise approaches artanh(*a*)*/a* for 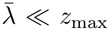. However, unlike the string density, it does not saturate for 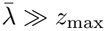 but grows linearly, 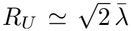 artanh(*a*)*/z*_max_, because the homogeneous topological reconnection rate 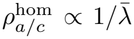 vanishes in this limit [Fig. 6j].

These results show that the analytical maximum entropy framework extends naturally beyond columnar translation invariance. Moreover, since depth-dependent columnar correlations only increase both densities, the predictions for the translation-invariant case provide lower bounds for the 3D defect statistics.

## VII. DRIFT OF PREFERRED ORIENTATION ACROSS CORTICAL DEPTH

Phase singularities have been established as 3D geometrical describers in previous sections. Despite their analytical clarity, defect-centric analysis of in-vivo imaging data is vulnerable to measurement noise [8]. Noise from various sources can distort pinwheel localization, leading to dislocations and spurious/hidden pinwheels.

We therefore consider a bulk statistic that rely on the distribution of single-cell receptive fields, rather than explicit singularity detection.

Within the maximum entropy framework, the distribution of pairwise differences in preferred orientation between two spatial locations, *θ* = *ϑ*(**x**_1_) − *ϑ*(**x**_2_), is defined as

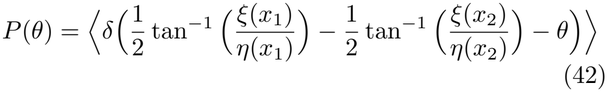

which evaluates to be

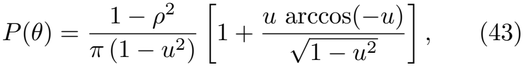

by assuming *u* = *ρ* cos 2*θ*, depending solely on the Pearson correlation coefficient between the considered neurons 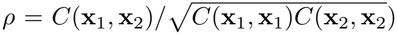 (see Sec. IV A in the Supplemental Material). The spatial dependence of *ρ* is omitted for the sake of brevity. Importantly, the full orientation-difference statistics collapse onto this single scalar parameter, regardless of their relative positions in the cube. Consequently, the behavior of *P* (*θ*) directly reflects the spatial decay of columnar correlations.

As *ρ* decreases with cortical depth, the distribution broadens, predicting gradual tuning drift at the population level (Fig. 7a), independent of the penetration angle (Fig. 7b). In the limit of small depth separation 1 −*ρ*≡ *ϵ* →0, the probability of observing orthogonal orientation difference along the same vertical axis increases linearly with *ϵ* (Fig. 7c). In this regime, the distribution can be approximated as a t-distribution with two degrees of freedom (see Sec. IV B in the Supplemental Material), featured by a heavy tail at large *θ*, rather than decaying exponentially in a Gaussian distribution (Fig. 7d).

**FIG. 7.**
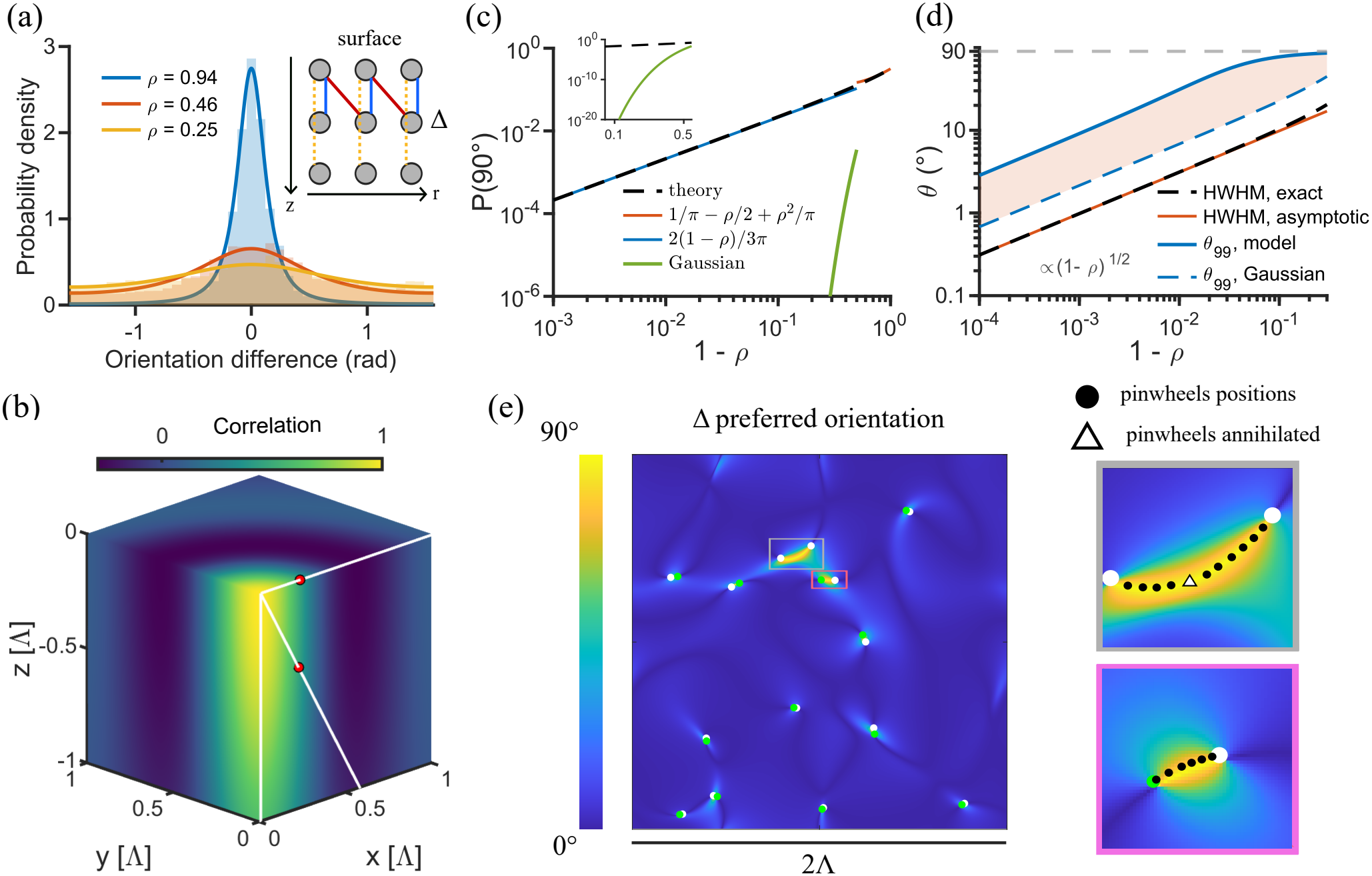
Distribution of spatial orientation turnover. (a) Pairwise orientation difference distributions between neurons residing over surface and in deeper layers, computed from the synthesized example in Fig. 2f. Histograms denote numerically sampled distributions, while dashed lines show the analytical predictions for the specified Pearson correlation *ρ*. The calculation Eq. (43) is independent of the penetration angle (see inset for illustration). (b) Two-point correlation within the three-dimensional orientation field as a function of their horizontal and vertical separation. White lines indicate straight penetrations at angles of 30° and 90°; the distance along each penetration at which *ρ* drops to 0.5 (red points) depends on the angle. (c) Probability density of orthogonal preferred orientations, *P* (90°), as a function of *ϵ* = 1 *− ρ* (black). Colored lines: asymptotic forms for weak (*ϵ →* 1) and strong correlation (*ϵ →* 0). Green: density at 90° of a normalized Gaussian with the same half width at half maximum (HWHM). (d) HWHM *θ*_*h*_ of the orientation difference distribution (black, dashed) and its asymptotic power law 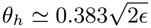 (orange), together with the 99th percentile *θ*_99_ of *θ* (blue, solid) and of a Gaussian with the same *θ*_*h*_ (blue, dashed). The shaded band, of constant width for *ϵ →*0, marks large orientation differences that the Gaussian cannot account for. (e) **Left:** Heatmap of preferred-orientation changes between surface neurons and a selected deeper layer. Surface and deep-layer pinwheels are overlaid as white and green dots, respectively. **Right:** Pinwheels located in intermediate layers are superimposed as black dots. Top: pinwheel annihilation at an intermediate layer (triangle) produces a U-motif. Bottom: inter-laminar pinwheel trajectories align with regions of large orientation turnover, suggesting a close relationship between orientation changes and pseudo defect dynamics.

To identify the origin of this turnover heterogeneity, we examine the spatial map of inter-laminar orientation differences. The resulting heatmap reveals that large orientation changes are not uniformly distributed, but instead form spatially clustered regions [Fig. 7e]. When horizontal pinwheel locations are superimposed, the termini of these clusters coincide with singularity positions. Furthermore, incorporating pinwheel trajectories across depth—including creation and annihilation events—shows systematic alignment between singularity motion and regions of elevated orientation turnover [Fig. 7e]. Together, these observations indicate that vertical pseudo pinwheel dynamics generate localized receptive-field instability, linking singularity motion to abruptly population level orientation transitions.

## VII. ESTIMATED U-MOTIF NUMBERS IN A CORTICAL VOLUME

U-motif statistics systematically characterize 3D OPMs with a finite columnar correlation length, whose nearby neurons along the vertical axis can differ substantially in their orientation preference. How many U-motifs should be observable once depth-resolved, wide-field imaging becomes reliable? Cat V1 covers 300– 400 mm^2^ of the cortical surface and extends about 1.5 mm in depth [33]. With an estimated column spacing of Λ≈1.2–1.5 mm [34], cat V1 compromises roughly 200 hypercolumns and a depth of about 1Λ.

The expected number of U-motifs can be predicted from Eq. (41) for any sampled volume size. We evaluated it at *z*_max_ = Λ, spanning all laminar layers, while varying the horizontal field size, the heterogeneity parameter *a*, and the mean columnar correlation length 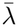. Even for 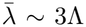 and a small field of 4Λ^2^, at least four U-motifs are expected [Fig. 8b]. The expected number grows linearly with the field size and increases further for smaller 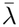 and larger *a* [Fig. 8a-b]. Consequently, for fields larger than 10Λ^2^ with moderate depth-dependent heterogeneity (*a* = 0.2), the probability of observing more than five U-motifs exceeds 50% for all columnar correlation lengths considered [Fig. 8c]. Taken together, U-motifs should be readily detectable in large-scale 3D imaging data.

**FIG. 8.**
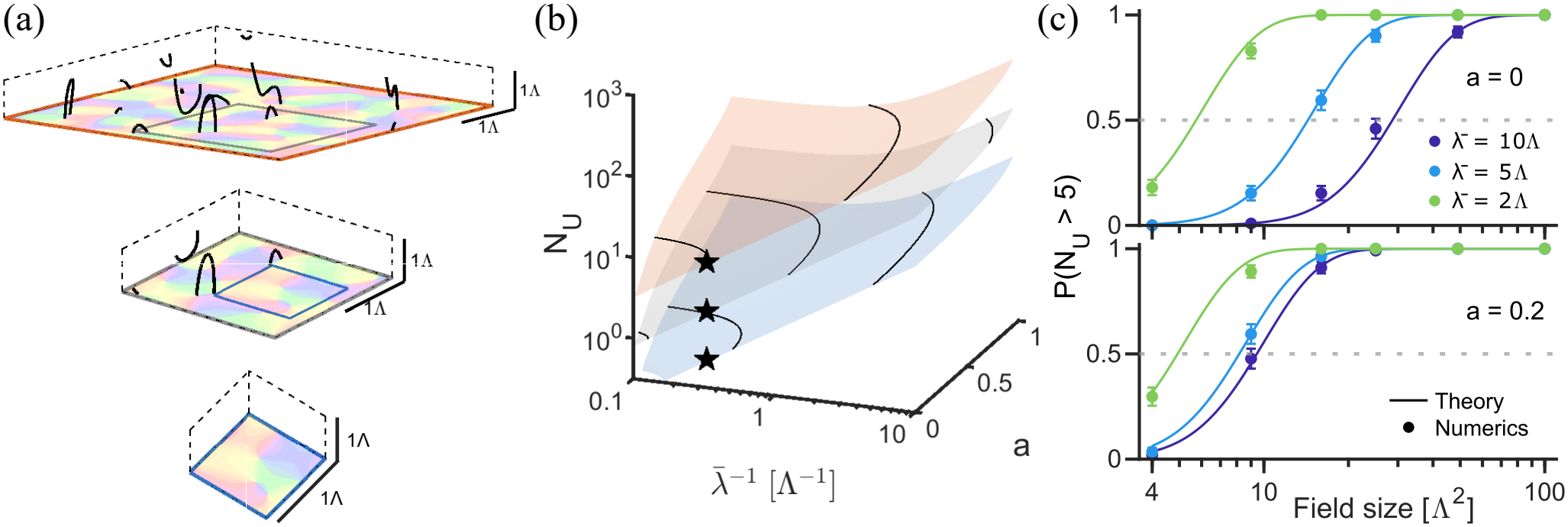
Number of U-motifs in a cortical volume spanning all laminae. (a) Example 3D orientation preference maps spanning the full cortical depth, *z*_max_ = Λ, comparable to that of cat V1, for horizontal field sizes of Λ^2^, 4Λ^2^, and 16Λ^2^ (*a* = 0, 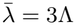. (b) Predicted number of U-motifs, calculated from Eq. (41), as a function of *a*, 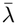 for the three field sizes in (a). Stars mark the parameters of the examples in (a). Contours mark *N*_U_ = 1, 10, and 100. (c) Probability of observing more than five U-motifs as a function of field size and 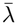, for *a* = 0 (top) and 0.2 (bottom), respectively. Dashed lines represent the theoretical prediction: a Poisson distribution whose mean is calculated from Eq. (41).

## IX. DISCUSSION

The 3D maximum entropy formulation developed here accommodates depth-dependent cortical structure while remaining minimally constrained [35]. By specializing to Gaussian random fields following symmetry conditions, it yields a benchmark statistical ensemble consistent with observed horizontal topological invariants while making explicit predictions for genuinely 3D functional organization. Our analysis above demonstrated that maximum entropy ensembles reproduce the statistical properties of both random wiring and dynamical models across a broad parameter regime. In this regard, these seemingly distinct mechanistic accounts [27] become statistically indistinguishable, which further suggests that early visual cortical architecture can be characterized primarily at the level of ensemble statistics rather than by a unique generative mechanism. Studying the cortical developmental patterning may therefore only need to ensure reproducibility of statistical invariants [36], without resolving the long-standing dichotomy between instructed and self-organized paradigms [37].

In addition, while surface pinwheel densities and charge correlations remain geometrically invariant, the statistics of vortex strings, U-motifs, and spatial orientation-difference distributions depend explicitly on the columnar correlation length and its depth profile. We derived analytical expressions for the expected vortex string length and topological reconnection rate as functions of the covariance kernel, establishing the scaling relations that govern their variation. In particular, the frequent observation of U-motif in distorted columnar structures was already suggested from the data [11]. Importantly, variations in layer 4C selectivity or moderate depth-dependent modulation of correlation length alter these three-dimensional descriptors only at subleading order. To probe biological plausibility, we deliberately considered extreme forms of laminar heterogeneity. In macaques, whether neurons in layer 4C are weakly selective or essentially unselective remains debated [38, 39], while here we examined the limiting case of a completely unselective layer 4C. Similarly, depth-dependent modulation of the correlation length was implemented in an exaggerated form: if choosing *a* = 0.5, the deepest layer was assigned a correlation length three times larger than that of superficial layers. Despite these deliberately strong perturbations, the resulting changes in defect statistics remain small, indicating that the theoretical predictions are robust to biologically plausible laminar heterogeneity and that the resulting observables provide robust signatures of depth-dependent cortical distortions.

Beyond singularity-based measures, we introduced orientation-difference distributions between spatially separated points as an alternative estimator of columnar correlation length. We showed that decreasing columnar correlation length leads to a proliferation of orientation turnover events across depth, but that these events are spatially localized: large domains of stability coexist with regions of rapid tuning drift associated with the motion of a subset of pinwheel centers. The theory thus predicts spatially structured turnover foci, an observation that can be precisely tested in laminar recordings [40], regardless of the electrode penetration angle [41]. Consistent with these predictions, early physiological studies reported abrupt changes of up to 90° in neuronal preferred orientation along single vertical electrode penetrations [42]. Within the present framework, these spatial discontinuities emerge naturally from finite columnar correlation lengths, providing a parsimonious explanation for otherwise puzzling observations.

Our results refine the common-design hypothesis concluded from 2D optical imaging data [8]. Universal surface statistics do not imply convergent 3D organizations, as species sharing similar horizontal quasi-periodic layouts may nonetheless differ substantially in vortex string topologies and columnar correlation structures. In this view, seemingly distinct architectures, ranging from exact functional columns to salt-and-pepper organizations [19], need not represent categorically different designs but rather correspond to extreme points within a common morphospace of admissible 3D cortical architectures. Intermediate organizations arise naturally as continuous deformations within this morphospace. The relevant evolutionary invariants may therefore reside not in specific mechanistic realizations but in statistical constraints on admissible covariance kernels, such as V1 surface area [43] or the central-to-peripheral retinal ganglion cell density ratio [9]. Each point in this morphospace corresponds not to a single architecture but to an ensemble of possible 3D orientation fields, whose geometric and topological properties are characterized by vortex strings and their connected U-motifs. Evolutionary diversification can thus be interpreted as motion through a constrained morphospace rather than transitions between fundamentally distinct generative principles.

Gaussian random fields provide a powerful statistical framework for complex spatiotemporal dynamics, with applications ranging from quantum billiards [44] to cosmological perturbation theory [45]. A natural probe of the underlying field structure is the geometry of its phase singularities, whose statistical mechanics has been developed in the context of ordered media [46] and random wave fields [32]. In particular, [32] derived analytical expressions for high-order singularity statistics in isotropic random fields, later confirmed experimentally in optical vortex systems [47]. These treatments, however, rely on translation invariance along the third spatial dimension. This symmetry is broken in the cortical orientation field, where the columnar dimension introduces explicit depth dependence through laminar heterogeneity, whether via variations in layer 4C selectivity or depth-dependent modulation of the correlation length.

In visual neuroscience, orientation pinwheels have been extensively studied as point singularities on the cortical surface [8], yet their extension into depth has remained largely inaccessible. This limitation has been primarily methodological, as conventional optical imaging techniques are restricted to surface measurements at the depth resolution of 500*µm* [48]. Recent advances in depth-resolved imaging techniques, including optical coherence tomography [11], ultra-high-field fMRI [49] and three-photon microscopy [50], now permit direct access to laminar spatiotemporal neuronal profiles. These developments render the 3D cortical organization an empirically testable object rather than a theoretical extrapolation from the surface.

A central challenge, however, is to quantify the exact deviations from ideal columnar organization. In principle, such distortions are encoded in the geometry and connectivity of vortex strings. Yet direct reconstruction of these structures from depth-resolved wide-field measurements is complicated by finite resolution and measurement noise [11]. Single-cell techniques such as two-photon imaging provide superior spatial resolution, but their limited field of view precludes reliable sampling of large-scale pinwheel statistics [19]. Consequently, topological defects inferred from experimental data are intrinsically probabilistic rather than deterministic. An apparent pinwheel, or a pair of vortex strings connected into a U-motif, may represent either genuine cortical organization or a noise-induced artifact. Failure to account for this uncertainty inevitably leads to an overestimation of columnar distortions. A statistical framework capable of assigning significance levels to individual defects and their topological reconnection events is therefore essential for extracting reliable three-dimensional architecture from noisy measurements.

Taken together, the theory identifies the minimal statistical structure required to reproduce observed two-dimensional map geometry while predicting explicit, testable deviations in three dimensions. The extension from surfaces to volumes does not merely add detail. Instead, it resolves an equivalence between mechanistic accounts that is exact in two dimensions but broken in three. However, the present framework does not address the generative origin of these distortions, nor does it specify the dynamical principles that drive the emergence of 3D structure during cortical development. Previous studies of 2D developmental dynamics have demonstrated how mature orientation fields deviated from Gaussian statistics into non-trivial geometries [8]. Extending these dynamical principles into three dimensions therefore constitutes a natural next step toward a theory of cortical pattern-formation capable of explaining how constrained morphologies are selected and maintained within the morphospace of admissible orientation fields [29].

## ACKNOWLEDGMENTS

We thank Andreas Neef, Matthias Haering, Tim Gollisch, Viola Priesemann, and Manuel Schottdorf for stimulating discussions, and Daniel Hillier for helpful comments on the manuscript. This work was supported by the Deutsche Forschungsgemeinschaft (DFG, German Research Foundation) 436260547 in relation to NeuroNex (National Science Foundation 2015276) & under Germany’s Excellence Strategy - EXC 2067/1-390729940, by the DFG - Project-ID 317475864 – SFB 1286, and SFB 1690/1 – B03, and by the DFG as part of the SPP 2205 - Project-ID 430156276. This work was further supported by the DAAD (German Academic Exchange Service, Project ID: 57754779); by the Else Kröner Fresenius Foundation via the Else Kröner Fresenius Center for Optogenetic Therapies; by a Research Grant from HFSP (Ref.-No: RGP025/2023, doi: 10.52044/HFSP.RGP0252023.pc.gr.168609) and by the Niedersächsisches Vorab of the VolkswagenStiftung through ZN3420 and the Göttingen Campus Institute for Dynamics of Biological Networks (ZN3326 & ZN3371).

## AUTHOR CONTRIBUTIONS

Conceptualization, F.W.; Methodology F.W., J.L. and L.Z.; Investigation F.W, J.L. and L.Z.; Writing F.W. and L.Z.; Funding Acquisition, F.W.; Resources, F.W.; Supervision, F.W.

## References

[1] T. W. B. Kibble, Topology of cosmic domains and strings, Journal of Physics A: Mathematical and General 9, 1387 (1976).

[2] B. J. Welsh, J. Gomatam, and A. E. Burgess, Three-dimensional chemical waves in the Belousov–Zhabotinskii reaction, Nature 304, 611 (1983).

[3] J. Christoph, M. Chebbok, C. Richter, J. Schröder-Schetelig, P. Bittihn, S. Stein, I. Uzelac, F. H. Fenton, G. Hasenfuß, R. F. Gilmour Jr., and S. Luther, Electromechanical vortex filaments during cardiac fibrillation, Nature 555, 667 (2018).

[4] R. J. Douglas and K. A. Martin, NEURONAL CIRCUITS OF THE NEOCORTEX, Annual Review of Neuroscience 27, 419 (2004).

[5] H. R. Wilson and J. D. Cowan, Excitatory and Inhibitory Interactions in Localized Populations of Model Neurons, Biophysical Journal 12, 1 (1972).

[6] D. H. Hubel and T. N. Wiesel, Receptive fields, binocular interaction and functional architecture in the cat’s visual cortex, The Journal of Physiology 160, 106 (1962).

[7] J. C. Horton and D. L. Adams, The cortical column: A structure without a function, Philosophical Transactions of the Royal Society B: Biological Sciences 360, 837 (2005).

[8] M. Kaschube, M. Schnabel, S. Löwel, D. M. Coppola, L. E. White, and F. Wolf, Universality in the Evolution of Orientation Columns in the Visual Cortex, Science 330, 1113 (2010).

[9] K. E. Schmidt and F. Wolf, Punctuated evolution of visual cortical circuits? Evidence from the large rodent Dasyprocta leporina, and the tiny primate Microcebus murinus, Current Opinion in Neurobiology 71, 110 (2021).

[10] S. Tanaka, C.-H. Moon, M. Fukuda, and S.-G. Kim, Three-dimensional visual feature representation in the primary visual cortex, Neural Networks 24, 1022 (2011).

[11] Y. Nakamichi, V. A. Kalatsky, H. Watanabe, T. Sato, U. M. Rajagopalan, and M. Tanifuji, 3D topology of orientation columns in visual cortex revealed by functional optical coherence tomography, Journal of Neurophysiology 119, 1562 (2018).

[12] D. H. Hubel and T. N. Wiesel, Receptive fields and functional architecture of monkey striate cortex, The Journal of Physiology 195, 215 (1968).

[13] D. H. Hubel and T. N. Wiesel, Ferrier lecture - Functional architecture of macaque monkey visual cortex, Proceedings of the Royal Society of London. B. Biological Sciences 198, 1 (1977).

[14] G. G. Blasdel and D. Fitzpatrick, Physiological organization of layer 4 in macaque striate cortex, Journal of Neuroscience 4, 880 (1984).

[15] S. D. V. Hooser, A. Roy, H. J. Rhodes, J. H. Culp, and D. Fitzpatrick, Transformation of Receptive Field Properties from Lateral Geniculate Nucleus to Superficial V1 in the Tree Shrew, Journal of Neuroscience 33, 11494 (2013).

[16] K. D. Harris and G. M. G. Shepherd, The neocortical circuit: Themes and variations, Nature Neuroscience 18, 170 (2015).

[17] L. Chariker, R. Shapley, and L.-S. Young, Orientation Selectivity from Very Sparse LGN Inputs in a Comprehensive Model of Macaque V1 Cortex, Journal of Neuroscience 36, 12368 (2016).

[18] J. Kremkow, J. Jin, Y. Wang, and J. M. Alonso, Principles underlying sensory map topography in primary visual cortex, Nature 533, 52 (2016).

[19] K. Ohki, S. Chung, Y. H. Ch’ng, P. Kara, and R. C. Reid, Functional imaging with cellular resolution reveals precise micro-architecture in visual cortex, Nature 433, 597 (2005).

[20] E. L. Grant, A. Hoerder-Suabedissen, and Z. Molnar, Development of the Corticothalamic Projections, Frontiers in Neuroscience 6, 10.3389/fnins.2012.00053 (2012).

[21] M. Chatterjee and J. Y. H. Li, Patterning and compartment formation in the diencephalon, Frontiers in Neuroscience 6, 10.3389/fnins.2012.00066 (2012).

[22] E. T. Jaynes, Information Theory and Statistical Mechanics. II, Physical Review 108, 171 (1957).

[23] E. T. Jaynes, Information Theory and Statistical Mechanics, Physical Review 106, 620 (1957).

[24] N. Mainali, R. A. da Silveira, and Y. Burak, Universal statistics of hippocampal place fields across species and dimensionalities, Neuron 113, 1110 (2025).

[25] F. Wolf and T. Geisel, Spontaneous pinwheel annihilation during visual development, Nature 395, 73 (1998).

[26] F. Wolf and T. Geisel, Universality in visual cortical pattern formation, Journal of Physiology-Paris Neurogeometry and Visual Perception, 97, 253 (2003).

[27] M. Schottdorf, W. Keil, D. Coppola, L. E. White, and F. Wolf, Random Wiring, Ganglion Cell Mosaics, and the Functional Architecture of the Visual Cortex, PLOS Computational Biology 11, e1004602 (2015).

[28] S.-B. Paik and D. L. Ringach, Retinal origin of orientation maps in visual cortex, Nature Neuroscience 14, 919 (2011).

[29] F. Wolf, Symmetry, Multistability, and Long-Range Interactions in Brain Development, Physical Review Letters 95, 208701 (2005).

[30] H. N. Mulholland, M. Kaschube, and G. B. Smith, Self-organization of modular activity in immature cortical networks, Nature Communications 15, 4145 (2024).

[31] M. Schnabel, M. Kaschube, S. Löwel, and F. Wolf, Random waves in the brain: Symmetries and defect generation in the visual cortex, The European Physical Journal Special Topics 145, 137 (2007).

[32] M. V. Berry and M. R. Dennis, Phase singularities in isotropic random waves, Proceedings of the Royal Society of London. Series A: Mathematical, Physical and Engineering Sciences 456, 2059 (2000).

[33] B. Payne and A. Peters, The Concept of Cat Primary Visual Cortex, in The Cat Primary Visual Cortex (Academic Press, San Diego, 2001) pp. 1–129.

[34] M. Kaschube, F. Wolf, T. Geisel, and S. Löwel, Genetic Influence on Quantitative Features of Neocortical Architecture, Journal of Neuroscience 22, 7206 (2002).

[35] W. Bialek, A. Cavagna, I. Giardina, T. Mora, E. Silvestri, M. Viale, and A. M. Walczak, Statistical mechanics for natural flocks of birds, Proceedings of the National Academy of Sciences 109, 4786 (2012).

[36] G. B. Smith, B. Hein, D. E. Whitney, D. Fitzpatrick, and M. Kaschube, Distributed network interactions and their emergence in developing neocortex, Nature Neuroscience 21, 1600 (2018).

[37] D. B. Brückner and G. Tkačik, Marr’s Three Levels for Embryonic Development: Information, Dynamical Systems, Gene Networks, PRX Life 4, 017001 (2026).

[38] D. L. Ringach, R. M. Shapley, and M. J. Hawken, Orientation Selectivity in Macaque V1: Diversity and Laminar Dependence, Journal of Neuroscience 22, 5639 (2002).

[39] M. Gur, I. Kagan, and D. M. Snodderly, Orientation and Direction Selectivity of Neurons in V1 of Alert Monkeys: Functional Relationships and Laminar Distributions, Cerebral Cortex 15, 1207 (2005).

[40] E. H. Murphy and N. Berman, The rabbit and the cat: A comparison of some features of response properties of single cells in the primary visual cortex, Journal of Comparative Neurology 188, 401 (1979).

[41] S. D. V. Hooser, J. A. F. Heimel, S. Chung, S. B. Nelson, and L. J. Toth, Orientation Selectivity without Orientation Maps in Visual Cortex of a Highly Visual Mammal, Journal of Neuroscience 25, 19 (2005).

[42] R. Bauer, A high probability of an orientation shift between layers 4 and 5 in central parts of the cat striate cortex, Experimental Brain Research 48, 245 (1982).

[43] C. L. A. Ho, R. Zimmermann, J. D. F. Weidinger, M. Prsa, M. Schottdorf, S. Merlin, T. Okamoto, K. Ikezoe, F. Pifferi, F. Aujard, A. Angelucci, F. Wolf, and D. Huber, Orientation Preference Maps in Microcebus murinus Reveal Size-Invariant Design Principles in Primate Visual Cortex, Current Biology 31, 733 (2021).

[44] M. V. Berry, Regular and irregular semiclassical wavefunctions, Journal of Physics A: Mathematical and General 10, 2083 (1977).

[45] A. R. Liddle and D. H. Lyth, Cosmological Inflation and Large-Scale Structure (Cambridge University Press, Cambridge, 2000).

[46] B. Halperin, Statistical mechanics of topological defects, in Physics of Defects, Les Houches Summer School, Session XXXV (North-Holland, Amsterdam, 1981) pp. 814–857.

[47] J. Leach, M. R. Dennis, J. Courtial, and M. J. Padgett, Knotted threads of darkness, Nature 432, 165 (2004).

[48] V. Ntziachristos, Going deeper than microscopy: The optical imaging frontier in biology, Nature Methods 7, 603 (2010).

[49] B. J. Edelman and E. Macé, Functional ultrasound brain imaging: Bridging networks, neurons, and behavior, Current Opinion in Biomedical Engineering 18, 100286 (2021).

[50] A. Klioutchnikov, D. J. Wallace, J. Sawinski, K.-M. Voit, Y. Groemping, and J. N. D. Kerr, A three-photon head-mounted microscope for imaging all layers of visual cortex in freely moving mice, Nature Methods 20, 610 (2023).

