## Supplemental Material for "Vortex-Strings organize the spatial coherence of orientation preference across cortical layers"

### CONTENTS



| | |
|---|---|
| I. Random Wiring Regime | 2 |
| II. String density | 3 |
| A. Kac–Rice formula and covariance matrix | 3 |
| B. Reduction to a Gaussian integral over the gradients | 4 |
| C. Closed-form evaluation | 5 |
| D. Limiting cases | 7 |
| E. Layer-dependent correlation length | 7 |
| III. U-motif Generation rate | 9 |
| A. Motivation | 9 |
| B. Preparation | 9 |
| C. Analytics derivation | 10 |
| D. Closed-form evaluation | 12 |
| E. Layer-dependent correlation length | 13 |
| IV. Orientation Difference Distribution | 14 |
| A. Closed-form evaluation | 15 |
| B. Orthogonal orientations | 16 |
| V. Field Synthesis and Numerical Parameters | 18 |
| VI. Minimal code example | 18 |
| References | 21 |

### I. RANDOM WIRING REGIME

In the main text we sketch the proof that orientation fields exhibit Gaussian statistics in the random wiring regime. Here we recap the foundation and provide a detailed proof.

A model class that favors a feed-forward type of orientation field emergence similar to the Hubel and Wiesel scheme [1] is a random wiring scheme. The receptive field of a retinal ganglion cell at position $\mathbf{x}_j = (x_j, y_j)^T$ in retinal space can be modeled by a radially symmetric function

$$\mathrm{GRF}_j\left(\mathbf{x}\right) = \pm f\left(\|\mathbf{x} - \mathbf{x}_j\|\right), \tag{S1}$$

with a global maximum of $f$ at the origin. This function is weighted by a plus or minus for ON or OFF center retinal ganglion cells, respectively. A shape used for the retinal ganglion cell receptive field is a Gaussian function

$$f\left(\|\mathbf{x} - \mathbf{x}_j\|\right) = \exp\left(-\frac{\|\mathbf{x} - \mathbf{x}_j\|^2}{2\sigma_r^2}\right). \tag{S2}$$

The receptive field of a visual cortical neuron at position y can be obtained by pooling over several retinal ganglion cell receptive fields

$$\mathrm{RF}_{\mathbf{y}_i}(\mathbf{x}) = \sum_j w_{ij} \mathrm{GRF}_j(\mathbf{x}). \tag{S3}$$

where $w_{ij}$ is a positive variable with a distribution that decays with distance $||y_i - x_j||$. The received input of neurons in cat's V1 can be estimated to about 10–25 retinal ganglion cells by the findings of about 20–40 cortical inputs from LGN X-relay cells and an expansion of 1.5–2 from X-cells in the retina to X-relay cells in the LGN. The response of a visual cortical neuron to a stimulus $I(x)$ can be described by an energy model

$$\mathcal{R}_{\mathbf{y}_i}(\mathbf{k}) = \left|\int \mathrm{d}^2x\, \mathrm{RF}_{\mathbf{y}_i}(\mathbf{x}) I(\mathbf{x})\right|^2, \tag{S4}$$

For a stimulus of oriented bars with the wave vector $\mathbf{k}$ the response is given by the Fourier transformation

$$\mathcal{R}_{\mathbf{y}_i}(\mathbf{k}) = \left|\int \mathrm{d}^2x\, \mathrm{RF}_{\mathbf{y}_i}(\mathbf{x}) e^{-i\mathbf{k}\mathbf{x}}\right|^2, \tag{S5}$$

If the number of retinal ganglion cells with uncorrelated positions is large at distances where the average strength of w is sufficiently large, the response $\mathcal{R}_{\mathbf{y}(\mathbf{k})}$ is Gaussian distributed. To be more precise, if the correlation length of retinal positions $L$ and the average support area

$A$ of w fulfills the condition $\sqrt{A} \gg L$ then $\mathcal{R}_{\mathbf{y}}(\mathbf{k})$ is Gaussian distributed. Alternatively, the response $\mathcal{R}_{\mathbf{y}_i}(\mathbf{k})$ is filtered by a smoothing kernel that leads to Gaussian statistics even for small support of $w$ as in [2]. For a support area size $B$ of the smoothing kernel, the previous condition generalizes to $\sqrt{A^2 + B^2} \gg L$.

In the random wiring scheme, orientation domains can be obtained by

$$\Psi(\mathbf{y}_i) \propto \int_0^\infty \mathrm{d}k\, k \int_0^\pi \mathrm{d}\theta\, \mathcal{R}_{\mathbf{y}_i}(\mathbf{k})\, e^{2i\theta} \tag{S6}$$

and measure the average response to oriented bars with wave vector $\mathbf{k} = k(\cos\theta, \sin\theta)^T$. Since the integral over different orientations of the stimulus is a linear operator and sums over Gaussian distributed variables, the orientation field $\Psi(\mathbf{y})$ is a Gaussian random field in the limit of continuous space, i.e. the ensemble is described by the first and second non-vanishing cumulants. If the distance distribution of RGC positions is translation invariant and radially symmetric, the mean of the orientation domains vanishes $\langle \Psi(\mathbf{y}) = 0 \rangle$. Furthermore, the 2-point correlation becomes rotation and translation invariant $\langle \Psi(\mathbf{y_1}) \bar{\Psi}(\mathbf{y_2}) = C(\|\mathbf{y}_1 - \mathbf{y}_2\|) \rangle$. Three-dimensional models can be obtained by assuming identical or similar visual inputs to V1 neurons along a vertical tract.

### II. STRING DENSITY

#### A. Kac–Rice formula and covariance matrix

For a three-dimensional orientation field $\Psi(\mathbf{x}) = \xi(\mathbf{x}) + i\eta(\mathbf{x})$, vortex strings are the lines on which $\xi = \eta = 0$. Their mean length per unit volume, the string density, is given by the Kac–Rice formula

$$\rho_3(\mathbf{x}) = \Big\langle \delta\big(\xi(\mathbf{x})\big)\, \delta\big(\eta(\mathbf{x})\big)\, \big|\nabla\xi(\mathbf{x}) \times \nabla\eta(\mathbf{x})\big| \Big\rangle. \tag{S7}$$

Evaluating Eq. (S7) requires the joint probability density of the field and its first derivatives at a single point, $\mu^T = (\mathcal{X}^T, \mathcal{V}^T)$ with

$$\mathcal{X}^T = (\xi, \xi_x, \xi_y, \xi_z), \qquad \mathcal{V}^T = (\eta, \eta_x, \eta_y, \eta_z), \tag{S8}$$

where subscripts denote partial derivatives. For a Gaussian field with phase-shift symmetry, $\Psi \to e^{i\vartheta}\Psi$, the mean vanishes, $\xi$ and $\eta$ are statistically independent with identical statistics, and the joint probability density reads

$$P(\mu) = \frac{1}{\sqrt{(2\pi)^8 \det \Sigma}} \exp\Big( -\tfrac{1}{2}\, \mu^T \Sigma^{-1} \mu \Big), \qquad \Sigma = \mathrm{diag}\big( \langle \mathcal{X}\mathcal{X}^T \rangle,\, \langle \mathcal{V}\mathcal{V}^T \rangle \big). \tag{S9}$$

We consider fields that are statistically homogeneous and isotropic in the horizontal plane, with separable horizontal and columnar correlations, $\langle \Psi(\mathbf{x})\overline{\Psi}(\mathbf{x}')\rangle = C_h(|\mathbf{r}-\mathbf{r}'|)\,C_c(z,z')$, where $\mathbf{r}=(x,y)$. The covariance then depends on depth $z$ only,

$$\langle \mathcal{X}\mathcal{X}^T\rangle = \langle \mathcal{V}\mathcal{V}^T\rangle = \frac{1}{2}\begin{pmatrix} c_A & 0 & 0 & c_D \\ 0 & c_G & 0 & 0 \\ 0 & 0 & c_G & 0 \\ c_D & 0 & 0 & c_C \end{pmatrix}, \tag{S10}$$

with

$$\begin{aligned} c_A(z) &= C_h(0)\,C_c(z,z), & c_D(z) &= \tfrac{1}{2}\,C_h(0)\,\partial_z C_c(z,z), \\ c_C(z) &= C_h(0)\,\partial_{z_1}\partial_{z_2}C_c(z_1,z_2)\big|_{z_1=z_2=z}, & c_G(z) &= -\tfrac{1}{2}\,C_c(z,z)\,\Delta C_h(0), \end{aligned} \tag{S11}$$

where $\Delta$ is the two-dimensional Laplacian. Horizontal and vertical derivatives are uncorrelated by horizontal isotropy, whereas $\xi$ and $\xi_z$ are correlated through $c_D$ whenever $C_c(z,z)$ depends on $z$. For all covariances considered here, $C_c(z,z)=1$, so that $c_D=0$.

#### B. Reduction to a Gaussian integral over the gradients

Each $4\times 4$ block in Eq. (S10) has determinant $c_G^2(c_A c_C - c_D^2)/16$, so that the normalization is

$$\frac{1}{\sqrt{(2\pi)^8 \det\Sigma}} = \left(\pi^4 c_G^2\,(c_A c_C - c_D^2)\right)^{-1}, \tag{S12}$$

and the inverse of each block reads

$$\langle \mathcal{X}\mathcal{X}^T\rangle^{-1} = \frac{2}{c_A c_C - c_D^2}\begin{pmatrix} c_C & 0 & 0 & -c_D \\ 0 & \dfrac{c_A c_C - c_D^2}{c_G} & 0 & 0 \\ 0 & 0 & \dfrac{c_A c_C - c_D^2}{c_G} & 0 \\ -c_D & 0 & 0 & c_A \end{pmatrix}. \tag{S13}$$

The delta functions in Eq. (S7) set $\xi=\eta=0$, which removes all terms in the exponent that involve $\xi$ or $\eta$, including the cross terms $\xi\xi_z$ and $\eta\eta_z$. Writing $\mathbf{a}=\nabla\xi$ and $\mathbf{b}=\nabla\eta$, we obtain

$$\begin{aligned} \rho_3 = {}& \left(\pi^4 c_G^2(c_A c_C - c_D^2)\right)^{-1}\int d^3a\,d^3b\;|\mathbf{a}\times\mathbf{b}| \\ & \times \exp\!\left[-\frac{1}{c_G}\left(\mathbf{a}^T Q\,\mathbf{a} + \mathbf{b}^T Q\,\mathbf{b}\right)\right], \qquad Q = \mathrm{diag}(1,1,\kappa), \end{aligned} \tag{S14}$$

where we introduced the dimensionless parameter

$$
\begin{aligned}
\kappa(z) &= \frac{c_G \, c_A}{c_A c_C - c_D^2} \\
&= -\frac{C_c(z,z)\,\Delta C_h(0)}{2\,C_h(0)} \left[ \partial_{z_1}\partial_{z_2} C_c(z_1,z_2)\Big|_{z_1=z_2=z} - \frac{\big(\partial_z C_c(z,z)\big)^2}{4\,C_c(z,z)} \right]^{-1}.
\end{aligned}
\tag{S15}
$$

Equation (S14) shows that, conditioned on $\xi = \eta = 0$, the gradients $\mathbf{a}$ and $\mathbf{b}$ are independent Gaussian vectors with covariance $\frac{c_G}{2}\,\mathrm{diag}(1,1,\kappa^{-1})$. Hence $\kappa$ is the ratio of the horizontal to the conditional vertical gradient variance, $\kappa = \mathrm{Var}(\xi_x)/\mathrm{Var}(\xi_z\,|\,\xi=0)$, since $\mathrm{Var}(\xi_z\,|\,\xi=0) = \frac{1}{2}\big(c_C - c_D^2/c_A\big) = c_G/(2\kappa)$. For the covariances considered here, $c_D = 0$, so that the conditional and unconditional variances coincide, $\mathrm{Var}(\xi_z\,|\,\xi=0) = \mathrm{Var}(\xi_z) = c_C/2$, and $\kappa = \mathrm{Var}(\xi_x)/\mathrm{Var}(\xi_z) = \mathrm{Var}(\partial_x\Psi)/\mathrm{Var}(\partial_z\Psi)$, as in Eq. (30).

#### C. Closed-form evaluation

We express the gradients in terms of independent standard normal vectors $\mathbf{u}, \mathbf{w} \sim \mathcal{N}(0, \mathbb{I}_3)$,

$$
\mathbf{a} = \sqrt{c_G/2}\; M\mathbf{u}, \qquad \mathbf{b} = \sqrt{c_G/2}\; M\mathbf{w}, \qquad M = \mathrm{diag}\big(1,1,\kappa^{-1/2}\big), \tag{S16}
$$

such that $M^T Q M = \mathbb{I}$, $\mathbf{a}^T Q\,\mathbf{a}/c_G = |\mathbf{u}|^2/2$ and

$$
d^3a = \det(\sqrt{c_G/2}M)\,d^3u = (c_G/2)^{3/2}\kappa^{-1/2}\,d^3u, \tag{S17}
$$

and likewise for $\mathbf{b}$.

For a diagonal matrix $M = \mathrm{diag}(m_1,m_2,m_3)$ one has $(M\mathbf{u})\times(M\mathbf{w}) = \mathrm{diag}(m_2m_3,\, m_1m_3,\, m_1m_2)\,(\mathbf{u}\times\mathbf{w})$, hence, with $\mathbf{W} \equiv \mathbf{u}\times\mathbf{w}$,

$$
|\mathbf{a}\times\mathbf{b}| = \frac{c_G}{2}\,\kappa^{-1/2}\sqrt{W_x^2 + W_y^2 + \kappa W_z^2}. \tag{S18}
$$

Inserting these expressions into Eq. (S14) gives

$$
\begin{aligned}
\rho_3 = {} & \Big(\pi^4 c_G^2 (c_A c_C - c_D^2)\Big)^{-1} \Big(\frac{c_G}{2}\Big)^4 \kappa^{-3/2} \\
& \times \int d^3u\,d^3w\, \sqrt{W_x^2 + W_y^2 + \kappa W_z^2}\; e^{-(|\mathbf{u}|^2+|\mathbf{w}|^2)/2}.
\end{aligned}
\tag{S19}
$$

The joint density of $\mathbf{u}, \mathbf{w}$ is $p(\mathbf{u},\mathbf{w}) = (2\pi)^{-3} e^{-(|\mathbf{u}|^2+|\mathbf{w}|^2)/2}$. Multiplying and dividing by $(2\pi)^3$, the integral therefore equals $(2\pi)^3 \langle \sqrt{W_x^2 + W_y^2 + \kappa W_z^2} \rangle_{\mathbf{u},\mathbf{w}}$. Collecting the prefactors and using $c_G/(c_A c_C - c_D^2) = \kappa/c_A$, we find

$$
\rho_3 = \rho_2\,\kappa^{-1/2} \left\langle \sqrt{W_x^2 + W_y^2 + \kappa W_z^2} \right\rangle_{\mathbf{u},\mathbf{w}}, \quad \rho_2 = \frac{c_G}{2\pi c_A}, \tag{S20}
$$

where $\rho_2$ is the pinwheel density per unit area in a horizontal section.

The remaining average is evaluated in three steps.

**a. Direction of W.** For any rotation $R$, $(R\mathbf{u}) \times (R\mathbf{w}) = R(\mathbf{u} \times \mathbf{w})$, while $(R\mathbf{u}, R\mathbf{w})$ has the same distribution as $(\mathbf{u}, \mathbf{w})$. The distribution of $\mathbf{W}$ is therefore rotation invariant. Writing $\mathbf{W} = |\mathbf{W}|\,\hat{\mathbf{W}}$, the conditional distribution of $\hat{\mathbf{W}}$ at fixed $|\mathbf{W}|$ is uniform on the unit sphere, so that $\hat{\mathbf{W}}$ is uniformly distributed and independent of $|\mathbf{W}|$.

**b. Magnitude of W.** $|\mathbf{W}|$ is the area of the parallelogram spanned by $\mathbf{u}$ and $\mathbf{w}$, $|\mathbf{W}| = |\mathbf{u}|\,|\mathbf{w}_\perp|$, where $\mathbf{w}_\perp$ is the projection of $\mathbf{w}$ onto the plane orthogonal to $\mathbf{u}$. In an orthonormal basis $\{\mathbf{u}/|\mathbf{u}|, \mathbf{e}_2, \mathbf{e}_3\}$ the components of $\mathbf{w}$ are again independent standard normal variables, because $\mathbf{w}$ is independent of $\mathbf{u}$ and its distribution is rotation invariant. Thus $\mathbf{w}_\perp = (\mathbf{w} \cdot \mathbf{e}_2, \mathbf{w} \cdot \mathbf{e}_3)$ is a two-dimensional standard normal vector independent of $\mathbf{u}$, and

$$\langle |\mathbf{W}| \rangle = \langle |\mathbf{u}| \rangle \, \langle |\mathbf{w}_\perp| \rangle = 2\sqrt{\tfrac{2}{\pi}} \cdot \sqrt{\tfrac{\pi}{2}} = 2, \tag{S21}$$

using the means of the $\chi_3$ and $\chi_2$ distributions.

**c. Angular average.** With $c = \hat{W}_z = \cos\theta$, where $\theta$ is the polar angle of $\hat{\mathbf{W}}$, one has $\hat{W}_x^2 + \hat{W}_y^2 = 1 - c^2$, so that $\sqrt{W_x^2 + W_y^2 + \kappa W_z^2} = |\mathbf{W}|\sqrt{1 + (\kappa - 1)c^2}$. Since $d\Omega = \sin\theta\, d\theta\, d\phi = dc\, d\phi$, a uniformly distributed direction has $c$ uniformly distributed on $[-1, 1]$. Using **a.** and **b.**,

$$\begin{aligned}
\left\langle \sqrt{W_x^2 + W_y^2 + \kappa W_z^2} \right\rangle_{\mathbf{u},\mathbf{w}} &= \langle |\mathbf{W}| \rangle \, \frac{1}{2} \int_{-1}^{1} \sqrt{1 + (\kappa - 1)c^2}\, dc \\
&= 2 \int_{0}^{1} \sqrt{1 + (\kappa - 1)c^2}\; dc.
\end{aligned} \tag{S22}$$

The integral equals $\frac{1}{2}\big[\sqrt{\kappa} + \operatorname{arcosh}\sqrt{\kappa}/\sqrt{\kappa - 1}\,\big]$ for $\kappa > 1$ and $\frac{1}{2}\big[\sqrt{\kappa} + \arccos\sqrt{\kappa}/\sqrt{1 - \kappa}\,\big]$ for $\kappa < 1$. Inserting into Eq. (S20) yields the final result, as Eq. (31)

$$\rho_3(z) = \rho_2\, F\big(\kappa(z)\big), \qquad F(\kappa) = \begin{cases} 1 + \dfrac{\arccos\sqrt{\kappa}}{\sqrt{\kappa(1 - \kappa)}}, & \kappa < 1, \\ 2, & \kappa = 1, \\ 1 + \dfrac{\operatorname{arcosh}\sqrt{\kappa}}{\sqrt{\kappa(\kappa - 1)}}, & \kappa > 1. \end{cases} \tag{S23}$$

#### D. Limiting cases

- $\kappa \to \infty$: $F(\kappa) = 1 + \ln(2\sqrt{\kappa})/\kappa + \cdots \to 1$, so that $\rho_3 \to \rho_2$. Strings become straight and aligned with the $z$-axis, and the string length per unit volume reduces to the pinwheel density per unit area.

- $\kappa \to 0$: $F(\kappa) = \dfrac{\pi}{2\sqrt{\kappa}}\left(1 + \tfrac{\kappa}{2} + \dots\right)$, i.e. $\rho_3 \simeq \pi\rho_2/(2\sqrt{\kappa})$.

#### E. Layer-dependent correlation length

Since the Kac–Rice formula, Eq. (S7), involves only the joint statistics of the field and its gradient at a single point, the result $\rho_3(z) = \rho_2 F(\kappa(z))$ holds pointwise for an arbitrary columnar covariance $C_c(z_1, z_2)$, provided $\kappa(z)$ is evaluated from Eq. (S15). This allows us to predict the string density for a depth-dependent columnar correlation length $\lambda(z)$ without further approximation.

**a. Nonstationary covariance.** We use the nonstationary Gaussian covariance

$$C_c(z_1, z_2) = \underbrace{\sqrt{\frac{2\lambda_1\lambda_2}{\lambda_1^2 + \lambda_2^2}}}_{P(z_1,z_2)} \times \exp\Big[\underbrace{-\frac{(z_1 - z_2)^2}{\lambda_1^2 + \lambda_2^2}}_{E(z_1,z_2)}\Big], \tag{S24}$$

with $\lambda_i \equiv \lambda(z_i)$. The prefactor $P$ guarantees positive definiteness for any smooth $\lambda(z) > 0$, and for constant $\lambda$ one recovers $P = 1$ and $C_c(z_1, z_2) = \exp[-(z_1 - z_2)^2/(2\lambda^2)]$.

**b. Derivatives on the diagonal.** Writing $S = \lambda_1^2 + \lambda_2^2$ and using $2\lambda_1\lambda_2 = S - (\lambda_1 - \lambda_2)^2$, we have

$$\ln C_c = \tfrac{1}{2}\ln(1 - q) - \frac{(z_1 - z_2)^2}{S}, \qquad q = \frac{(\lambda_1 - \lambda_2)^2}{S}. \tag{S25}$$

Both terms and their first derivatives vanish on the diagonal $z_1 = z_2 = z$, so that $C_c(z, z) = 1$, $\partial_z C_c(z, z) = 0$, and $\partial_{z_1}\partial_{z_2} C_c = \partial_{z_1}\partial_{z_2} \ln C_c$ there. With $\partial_{z_1}\partial_{z_2} q = -\lambda'^2/\lambda^2$ and $\partial_{z_1}\partial_{z_2}(z_1 - z_2)^2 = -2$ on the diagonal, we obtain

$$\partial_{z_1}\partial_{z_2} C_c\big|_{z_1=z_2=z} = \frac{1}{\lambda(z)^2}\Big(1 + \frac{\lambda'(z)^2}{2}\Big). \tag{S26}$$

**c. Local anisotropy parameter.** Inserting these results into Eq. (S15) and using $\langle k_h^2 \rangle \equiv -\Delta C_h(0)/C_h(0) = 4\pi\rho_2$, we obtain

$$\kappa(z) = \frac{\langle k_h^2 \rangle}{2}\,\frac{\lambda(z)^2}{1 + \lambda'(z)^2/2}. \tag{S27}$$

Compared with the homogeneous case, $\kappa = \langle k_h^2 \rangle \lambda^2/2$, the correlation length is replaced by its local value, and the effective columnar correlation length is further reduced to $\lambda/\sqrt{1 + \lambda'^2/2}$.

**d. Depth-averaged string density.** Since $C_h$ does not depend on depth, $\rho_2$ is constant, and the mean string density of a slab of thickness $z_{\max}$ is

$$\frac{\bar{\rho}_3}{\rho_2} = \frac{1}{z_{\max}} \int_0^{z_{\max}} F\big(\kappa(z)\big)\, dz. \tag{S28}$$

The ratio to the homogeneous prediction with the same mean correlation length $\lambda$, shown in Fig. 6(i), is therefore

$$R(\lambda, a) = \frac{\big\langle F(\kappa(z)) \big\rangle_z}{F(\bar{\kappa})}, \qquad \bar{\kappa} = \frac{\langle k_h^2 \rangle \lambda^2}{2}. \tag{S29}$$

For the linear profile of Eq. (40), $\lambda(z) = (1 - a + 2az/z_{\max})\lambda$, the gradient $\lambda' = 2a\lambda/z_{\max}$ is constant.

**e. Small correlation length.** For $\lambda \ll z_{\max}$ the gradient term is negligible, $\lambda' \ll 1$, and $\kappa \ll 1$, so that $F \simeq \pi/(2\sqrt{\kappa}) \propto 1/\lambda(z)$. The ratio then reduces to the depth average of $1/\lambda(z)$,

$$R \simeq \lambda \bigg\langle \frac{1}{\lambda(z)} \bigg\rangle_z = \frac{1}{2a} \ln \frac{1 + a}{1 - a} = \frac{\operatorname{artanh} a}{a}, \tag{S30}$$

independent of $\lambda$ and of the horizontal spectrum.

**f. Large correlation length.** For $\lambda' \gg 1$, i.e. $\lambda \gg z_{\max}/(2a)$, one has $1 + \lambda'^2/2 \simeq \lambda'^2/2$, and Eq. (S27) becomes independent of $\lambda$,

$$\kappa(z) \simeq \langle k_h^2 \rangle \bigg( \frac{z_{\max}}{2a} \bigg)^2 \bigg( 1 - a + \frac{2az}{z_{\max}} \bigg)^2. \tag{S31}$$

At the same time, $\bar{\kappa} \to \infty$, so that $F(\bar{\kappa}) \to 1$, and the ratio approaches the $\lambda$-independent plateau

$$R_\infty = \frac{1}{z_{\max}} \int_0^{z_{\max}} F\big(\kappa(z)\big)\, dz. \tag{S32}$$

To evaluate this average, we introduce $x \equiv \sqrt{\kappa(z)}$. By Eq. (S31), $x$ is linear in $z$ with constant slope $dx/dz = \sqrt{\langle k_h^2 \rangle}$, and ranges between

$$x_\pm = \frac{z_{\max} \sqrt{\langle k_h^2 \rangle}}{2a} (1 \pm a), \qquad x_+ - x_- = z_{\max} \sqrt{\langle k_h^2 \rangle}. \tag{S33}$$

Hence $dz/z_{\max} = dx/(x_+ - x_-)$, and the depth average becomes a uniform average over $x \in [x_-, x_+]$. With $\sqrt{\kappa} = x$ and $\sqrt{\kappa(\kappa - 1)} = x\sqrt{x^2 - 1}$, Eq. (S23) gives $F(x^2) = 1 + \operatorname{arcosh} x / \left(x\sqrt{x^2 - 1}\right)$, so that

$$R_\infty = 1 + \frac{1}{x_+ - x_-} \int_{x_-}^{x_+} \frac{\operatorname{arcosh} x}{x\sqrt{x^2 - 1}} \, dx. \tag{S34}$$

### III. U-MOTIF GENERATION RATE

#### A. Motivation

Numerical simulations show that the fraction of U motifs increases as the columnar correlation length decreases [Fig. 2c-g]. The appearance or disappearance of a U motif corresponds to the creation or annihilation of a horizontal pinwheel [Fig. 4b]. We therefore seek an analytical description of the rate of the horizontal pinwheel creation and annihilation events.

#### B. Preparation

In the main text, the translation-invariant columnar correlation function was assumed to be

$$C_c(z_1 - z_2) = \exp\left[-\frac{(z_1 - z_2)^2}{2\lambda^2}\right]. \tag{S35}$$

The problem can therefore be formulated as follows: given the 2D orientation field at the cortical surface $\phi(z_0)$, what is the expected density of U motifs when the map is extended to a depth $z_n$? Under the Gaussian random field approximation, the field at depth $z_n$ can be written as

$$\phi(z_n) = C_c(\Delta z_n)\, \phi(z_0) + \sqrt{1 - C_c^2(\Delta z_n)}\, \phi_*, \tag{S36}$$

where $\phi_*$ is an independent two–dimensional Gaussian random field with the same statistical properties as $\phi(z_0)$ and $\phi(z_n)$. For convenience we introduce

$$C_n = C_c(\Delta z_n), \tag{S37}$$

so that

$$\phi(z_n) = C_n\, \phi(z_0) + \sqrt{1 - C_n^2}\, \phi_*. \tag{S38}$$

Pinwheel creation or annihilation occurs at points where both the real and imaginary parts of the complex orientation field vanish and their gradients colinear [Fig. 4c]. Writing the field as $\phi = \xi + i\eta$, this condition implies that

$$\nu = \partial_x \xi \, \partial_y \eta - \partial_y \xi \, \partial_x \eta \tag{S39}$$

vanishes. The number of pinwheel events located at $(x_i, y_i, z_j)$ can therefore be written as

$$\sum_{i,j} \delta(x - x_i)\delta(y - y_i)\delta(z - z_j) = \delta(\xi(x))\, \delta(\eta(x))\, \delta(v(x)) \left| \det \frac{\partial(\xi, \eta, v)}{\partial(x, y, z)} \right| . \tag{S40}$$

The ensemble-averaged number of events in a volume $A$ is thus

$$\langle N \rangle = \int_A d^3x \left\langle \delta(\phi(x))\delta(v(x)) \left| \det \frac{\partial(\xi, \eta, v)}{\partial(x, y, z)} \right| \right\rangle. \tag{S41}$$

From this expression the local density of pinwheel events follows as

$$\rho = \left\langle \delta(\phi(x))\delta(v(x)) \left| \det \frac{\partial(\xi, \eta, v)}{\partial(x, y, z)} \right| \right\rangle. \tag{S42}$$

Because the columnar correlation function is translation invariant, the rate of horizontal pinwheel creation or annihilation (topological reconnection) is uniform across cortical laminae and depends only on the horizontal position. Consequently,

$$N = \int_{z_0}^{z_n} dz \int dx \, dy \, \rho_{a/c}(x, y, z). \tag{S43}$$

For small laminar separations $\Delta z$, the density can be treated as depth independent,

$$\int dx \, dy \, \rho_{a/c}(x, y, z) = \lim_{\Delta z \to 0} \frac{N_{a/c}^{\Delta z}}{\Delta z}, \tag{S44}$$

which leads to the spatially averaged rate

$$\rho = \langle \rho_{a/c}(x, y) \rangle_{x,y}. \tag{S45}$$

#### C. Analytics derivation

We now evaluate

$$\langle \rho_{a/c}^n(x) \rangle = \left\langle \delta(\xi_n)\delta(\eta_n)\delta(\nu_n) \left| \det \frac{\partial(\xi_n, \eta_n, \nu_n)}{\partial(x, y, z)} \right| \right\rangle. \tag{S46}$$

The quantity

$$\nu_n = \partial_x \xi_n \partial_y \eta_n - \partial_y \xi_n \partial_x \eta_n \tag{S47}$$

can be expanded using the decomposition of $\phi(z_n)$:

$$\nu_n = C_n^2 \nu_0 + C_n \sqrt{1 - C_n^2}\, \omega + (1 - C_n^2)\nu_*, \tag{S48}$$

where

$$\nu_0 = \partial_x \xi_0 \partial_y \eta_0 - \partial_y \xi_0 \partial_x \eta_0, \tag{S49}$$

$$\nu_* = \partial_x \xi_* \partial_y \eta_* - \partial_y \xi_* \partial_x \eta_*, \tag{S50}$$

$$\omega = \partial_x \xi_0 \partial_y \eta_* - \partial_y \xi_0 \partial_x \eta_* + \partial_x \xi_* \partial_y \eta_0 - \partial_y \xi_* \partial_x \eta_0. \tag{S51}$$

Expanding the Jacobian factor in Eq. (S46) along the z-column gives

$$\left| \det \frac{\partial(\xi_n, \eta_n, \nu_n)}{\partial(x, y, z)} \right| = \Big| \nu_n \partial_z \nu_n + \partial_z \xi_n D_\eta - \partial_z \eta_n D_\xi \Big|, \tag{S52}$$

with

$$D_\eta = \det \begin{pmatrix} \partial_x \eta_n & \partial_x \nu_n \\ \partial_y \eta_n & \partial_y \nu_n \end{pmatrix}, \tag{S53}$$

$$D_\xi = \det \begin{pmatrix} \partial_x \xi_n & \partial_x \nu_n \\ \partial_y \xi_n & \partial_y \nu_n \end{pmatrix}. \tag{S54}$$

Due to the presence of $\delta(\nu_n)$, $\nu_n \partial_z \nu_n$ can be effectively removed. For the rest two terms, in the limit $\Delta z \to 0$ only leading terms survive, giving

$$D_\eta = \alpha, \qquad D_\xi = \beta, \tag{S55}$$

with

$$\alpha = \partial_x \eta_0 \partial_y \nu_0 - \partial_y \eta_0 \partial_x \nu_0, \tag{S56}$$

$$\beta = \partial_x \xi_0 \partial_y \nu_0 - \partial_y \xi_0 \partial_x \nu_0. \tag{S57}$$

Using

$$\lim_{z \to 0} \partial_z C_n = 0, \tag{S58}$$

$$\lim_{z \to 0} \partial_z \sqrt{1 - C_n^2} = \sqrt{-C_c''(0)} = \frac{1}{\lambda}, \tag{S59}$$

the Jacobian determinant reduces to

$$\Big| \frac{1}{\lambda} (\xi_* \alpha - \eta_* \beta) \Big| = \frac{1}{\lambda} \Big| \xi_* \alpha - \eta_* \beta \Big|. \tag{S60}$$

Substituting this result into Eq. (S46) finally yields

$$\langle \rho_{a/c}(x) \rangle = \frac{1}{\lambda} \langle \delta(\xi_n) \delta(\eta_n) \delta(\nu_n) \Big| \xi_* \alpha - \eta_* \beta \Big| \rangle \tag{S61}$$

#### D. Closed-form evaluation

Denote

$$c_z = \langle \xi^2 \rangle = \langle \eta^2 \rangle, \qquad c_G = \langle \xi_x^2 \rangle = \langle \xi_y^2 \rangle = \langle \eta_x^2 \rangle = \langle \eta_y^2 \rangle. \tag{S62}$$

Integration over $\delta(\xi_0), \delta(\eta_0)$ gives the density $1/(2\pi c_z)$, and turns Eq. (S61) conditional on $\xi_0 = \eta_0 = 0$:

$$\rho_{a/c} = \frac{1}{\lambda} \sqrt{\frac{2c_z}{\pi}} \frac{1}{2\pi c_z} \Gamma, \quad \Gamma \equiv \langle \delta(\nu_0) \sqrt{\alpha^2 + \beta^2} \Big| \xi_0 = \eta_0 = 0 \rangle. \tag{S63}$$

**a. Geometric interpretation of** $\nu_0$ $\nu_0 = 0$ indicates $\nabla \xi_0 \parallel \nabla \eta_0$. Therefore we can transform the coordinate into $\nabla \xi_0 = (a, 0), \nabla \eta_0 = (b, 0)$.

**b. Simplify** $\alpha, \beta$ Since $\partial_y \xi_0 = \partial_y \eta_0 = 0$, we have

$$\partial_y \nu_0 = a \partial_y^2 \eta_0 - b \partial_y^2 \xi_0, \quad \alpha = b \partial_y \nu_0, \quad \beta = a \partial_y \nu_0 \tag{S64}$$

thus

$$\sqrt{\alpha^2 + \beta^2} = \sqrt{a^2 + b^2} \, |a \partial_y^2 \eta_0 - b \partial_y^2 \xi_0| \tag{S65}$$

**c. Average the second-order derivatives** We use the formula for the conditional variance of a Gaussian variable

$$\sigma_c^2 = \text{Var}(\partial_y^2 f | f = 0) = \langle (\partial_y^2 f)^2 \rangle - \frac{\langle f \partial_y^2 f \rangle^2}{\langle f^2 \rangle} = c_z (\frac{3}{8} m_4 - \frac{1}{4} m_2^2). \tag{S66}$$

with the spectral distance defined as

$$m_2 = \int k^2 P d^2 k = \langle k^2 \rangle, \quad m_4 = \int k^4 P d^2 k = \langle k^4 \rangle \tag{S67}$$

Therefore

$$\langle \sqrt{\alpha^2 + \beta^2} \Big| \xi_0 = \eta_0 = 0 \rangle = \sqrt{\frac{2}{\pi}} \sigma_c (a^2 + b^2) \tag{S68}$$

**d.** $\delta(\nu_0)$ Denote $r = |\nabla \xi_0|$, and then decompose $\nabla \eta_0$ into a parallel component $q_\parallel$ and a perpendicular component $q_\perp$, with $q_\parallel, q_\perp \overset{\text{i.i.d.}}{\sim} \mathcal{N}(0, c_G)$. Therefore $\nu_0 = r q_\perp$, $\delta(\nu_0) = \delta(q_\perp)/r$, $a = r$, $b = q_\parallel$. Since $r$ follows the Rayleigh distribution, $\langle r \rangle = \sqrt{\pi c_G / 2}, \langle 1/r \rangle = \sqrt{\pi / 2 c_G}$, so

$$\langle \delta(\nu_0)(a^2 + b^2) \rangle = \frac{1}{\sqrt{2\pi c_G}} \langle r + \frac{q_\parallel^2}{r} \rangle = \frac{1}{\sqrt{2\pi c_G}} (\sqrt{\frac{\pi c_G}{2}} + c_G \sqrt{\frac{\pi}{2 c_G}}) = 1. \tag{S69}$$

as such $\Gamma = \sqrt{2/\pi} \sigma_c$. Finally, we have

$$\rho_{a/c} = \frac{1}{\pi^2 \lambda} \sqrt{\frac{3}{8} m_4 - \frac{1}{4} m_2^2}. \tag{S70}$$

#### E. Layer-dependent correlation length

As for the string density, the Kac–Rice expression, Eq. (S46), involves only the joint statistics of the field and its derivatives at a single point. The stationarity of $C_c$ entered the derivation of Sec. III C only through the decomposition of $\phi(z_n)$, which we now generalize to an arbitrary separable covariance $C_h(|\mathbf{r} - \mathbf{r}'|)\, C_c(z_1, z_2)$.

**a. Decomposition for a nonstationary columnar covariance.** For an arbitrary $C_c(z_1, z_2)$, the decomposition of Sec. III C generalizes to the Gaussian regression of $\phi(z')$, $z' = z + \Delta z$, on $\phi(z)$,

$$\phi(z') = \beta_n\, \phi(z) + s_n\, \phi_*, \qquad \beta_n = \frac{C_c(z', z)}{C_c(z, z)}, \qquad s_n^2 = \frac{C_c(z', z')\, C_c(z, z) - C_c(z', z)^2}{C_c(z, z)^2}, \tag{S71}$$

where $\phi_*$ has the same statistics as $\phi(z)$. Because the covariance is separable, the regression coefficient $\beta_n$ is the same at all horizontal positions, so that $\phi_*$ is independent of the entire layer $\phi(\cdot, z)$, including all its horizontal derivatives, $\langle [\phi(\mathbf{r}, z') - \beta_n \phi(\mathbf{r}, z)]\, \overline{\phi(\mathbf{r}', z)} \rangle = C_h(\mathbf{r} - \mathbf{r}')\, [C_c(z', z) - \beta_n C_c(z, z)] = 0$. For a stationary covariance, $\beta_n = C_n$ and $s_n^2 = 1 - C_n^2$.

Writing $A = C_c(z, z)$, $A_1 = \partial_{z_1} C_c|_{z_1 = z_2 = z} = \frac{1}{2} \partial_z A$ and $A_{12} = \partial_{z_1} \partial_{z_2} C_c|_{z_1 = z_2 = z}$, and expanding to second order in $\Delta z$, one finds $\beta_n = 1 + (A_1/A)\, \Delta z + O(\Delta z^2)$ and $s_n = \Delta z / \lambda_{\text{eff}} + O(\Delta z^2)$, with

$$\frac{1}{\lambda_{\text{eff}}^2} = \frac{A_{12}}{A} - \frac{A_1^2}{A^2} = \frac{\langle k_h^2 \rangle}{2\kappa(z)}, \tag{S72}$$

where the last equality follows from Eq. (S15). Hence

$$\partial_z \phi = \frac{A_1}{A}\, \phi + \frac{1}{\lambda_{\text{eff}}}\, \phi_*. \tag{S73}$$

The first term reflects the depth dependence of the field amplitude; it is proportional to $\phi$ itself and is removed by $\delta(\xi)\delta(\eta)$ in Eq. (S46). All remaining steps of Sec. III C therefore carry over unchanged with $1/\lambda \to 1/\lambda_{\text{eff}}$, and the local rate of pinwheel creation and annihilation reads

$$\rho_{a/c}(z) = \frac{K}{\lambda_{\text{eff}}(z)}, \qquad K = \frac{1}{\pi^2} \sqrt{\tfrac{3}{8} m_4 - \tfrac{1}{4} m_2^2}. \tag{S74}$$

Through Eq. (S72), the same local parameter $\kappa(z)$ controls both the string density, Eq. (S23), and the rate of horizontal pinwheel events.

**b. Nonstationary Gaussian covariance.** For the covariance of Eq. (S24), $\kappa(z)$ is given by Eq. (S27), and

$$\rho_{a/c}(z) = K \, \frac{\sqrt{1 + \lambda'(z)^2/2}}{\lambda(z)}. \tag{S75}$$

The effective columnar correlation length is the same as for the string density, $\lambda/\sqrt{1 + \lambda'^2/2}$. The total number of events per unit area in a slab of thickness $z_{\max}$ is

$$\frac{N_{a/c}}{A} = K \int_0^{z_{\max}} \frac{\sqrt{1 + \lambda'(z)^2/2}}{\lambda(z)} \, dz. \tag{S76}$$

**c. Linear profile.** For $\lambda(z) = (1 - a + 2az/z_{\max})\bar{\lambda}$, the gradient $\lambda' = 2a\lambda/z_{\max}$ is constant and $\bar{\lambda}\langle 1/\lambda(z) \rangle_z = \operatorname{artanh}(a)/a$. The ratio to the homogeneous rate with the same mean correlation length, $\rho_{a/c}^{\text{hom}} = K/\lambda$, is therefore

$$R_U(\bar{\lambda}, a) = \frac{\langle \rho_{a/c}(z) \rangle_z}{\rho_{a/c}^{\text{hom}}} = \sqrt{1 + \frac{2a^2\bar{\lambda}^2}{z_{\max}^2}} \; \frac{\operatorname{artanh} a}{a}, \tag{S77}$$

which holds for all $\lambda$, without further approximation.

**d. Limiting cases.** For $\bar{\lambda} \ll z_{\max}$, $R_U \simeq \operatorname{artanh}(a)/a$, which coincides with the small-$\lambda$ limit of the string-density ratio, Eq. (S30): in both cases the depth dependence enters only through the average of $1/\lambda(z)$. For $\bar{\lambda} \gg z_{\max}$, by contrast, $R_U \simeq \sqrt{2}\,\bar{\lambda} \operatorname{artanh}(a)/z_{\max}$ grows linearly with $\lambda$, whereas the string-density ratio saturates. In this limit the homogeneous rate vanishes, $\rho_{a/c}^{\text{hom}} \propto 1/\lambda \to 0$.

### IV. ORIENTATION DIFFERENCE DISTRIBUTION

We define the distribution of orientation differences between two cortical positions $x_1$ and $x_2$ as

$$P(\theta) = \left\langle \delta\!\left( \frac{1}{2} \arctan \frac{\xi(x_1)}{\eta(x_1)} - \frac{1}{2} \arctan \frac{\xi(x_2)}{\eta(x_2)} - \theta \right) \right\rangle, \tag{S78}$$

For zero-mean, shift-symmetric Gaussian fields, the joint distribution of $\xi$ (and similarly for $\eta$) is

$$p(\xi(x_1), \xi(x_2)) = \frac{1}{2\pi\sqrt{\det \Sigma}} \exp\left[ -\frac{1}{2} (\xi_1, \xi_2) \Sigma^{-1} (\xi_1, \xi_2)^T \right], \tag{S79}$$

with covariance matrix

$$\Sigma = \frac{1}{2} \begin{pmatrix} C(x_1, x_1) & C(x_1, x_2) \\ C(x_1, x_2) & C(x_2, x_2) \end{pmatrix}, \quad C(x_i, x_j) = 2\langle \xi(x_i)\xi(x_j) \rangle = 2\langle \eta(x_i)\eta(x_j) \rangle. \tag{S80}$$

#### A. Closed-form evaluation

**a. Coordinate Transformation** To simplify the integral over the joint distribution, we change to polar coordinates:

$$\xi_i = r_i \sin\alpha_i, \qquad \eta_i = r_i \cos\alpha_i \quad \Rightarrow \quad \phi_i = \frac{1}{2}\alpha_i, \quad d\xi_i d\eta_i = r_i dr_i d\alpha_i. \tag{S81}$$

Denoting $C(x_1, x_1) = a$, $C(x_2, x_2) = b$, and $C(x_1, x_2) = c$, the distribution becomes

$$\begin{aligned} P(\theta) = {} & \frac{1}{2\pi^2(ab - c^2)} \int_0^{2\pi} d\alpha_1 \int_0^{2\pi} d\alpha_2 \int_0^\infty dr_1 \int_0^\infty dr_2 \, 2r_1 r_2 \, \delta(\alpha_1 - \alpha_2 - 2\theta) \\ & \times \exp\left[ - \frac{br_1^2 + ar_2^2 - 2cr_1 r_2 \cos(\alpha_1 - \alpha_2)}{ab - c^2} \right]. \end{aligned} \tag{S82}$$

Introducing dimensionless variables

$$x = r_1 \sqrt{\frac{b}{D}}, \quad y = r_2 \sqrt{\frac{a}{D}}, \quad D = ab - c^2, \quad \rho = \frac{c}{\sqrt{ab}}, \tag{S83}$$

we obtain

$$P(\theta) = \frac{2(1 - \rho^2)}{\pi} \int_0^\infty dx \int_0^\infty dy \, xy \exp[-(x^2 + y^2 - 2\rho xy \cos 2\theta)]. \tag{S84}$$

**b. Polar Integration** Switching to polar coordinates in the first quadrant:

$$x = r\cos\psi, \quad y = r\sin\psi, \quad r \in [0, \infty), \, \psi \in [0, \pi/2], \quad dxdy = rdrd\psi, \tag{S85}$$

gives

$$xy \, dxdy = r^3 \cos\psi \sin\psi \, drd\psi, \quad x^2 + y^2 - 2\rho xy \cos 2\theta = r^2(1 - \rho \sin 2\psi \cos 2\theta). \tag{S86}$$

Performing the $r$-integral using $\int_0^\infty r^3 e^{-Ar^2} dr = \frac{1}{2A^2}$ yields

$$P(\theta) = \frac{1 - \rho^2}{\pi} \int_0^{\pi/2} \frac{\sin 2\psi \, d\psi}{(1 - \rho \sin 2\psi \cos 2\theta)^2}. \tag{S87}$$

Changing variables $u = 2\psi$, $du = 2d\psi$ gives

$$P(\theta) = \frac{1 - \rho^2}{2\pi} \int_0^\pi \frac{\sin u \, du}{(1 - \rho \cos 2\theta \sin u)^2}. \tag{S88}$$

**c. Final Integration** Introducing $k = \rho \cos 2\theta$ and using standard calculus techniques, the integral evaluates to

$$\begin{aligned} P(\theta) = {} & \frac{1 - \rho^2}{2\pi(1 - \rho^2 \cos^2 2\theta)^{3/2}} \Bigg[ \pi\rho \cos 2\theta + 2\rho \cos 2\theta \arctan\left( \frac{\rho \cos 2\theta}{\sqrt{1 - \rho^2 \cos^2 2\theta}} \right) \\ & + 2\sqrt{1 - \rho^2 \cos^2 2\theta} \Bigg]. \end{aligned} \tag{S89}$$

This closed-form result provides the orientation difference distribution $P(\theta)$ as a function of the inter-site correlation $\rho$.

**d. Simplified form of $P(\theta)$.** Using $\arctan\left(u/\sqrt{1-u^2}\right) = \arcsin u$ and $\frac{\pi}{2} + \arcsin u = \arccos(-u)$, Eq. (S89) can be written compactly as

$$P(\theta) = \frac{1-\rho^2}{\pi\,(1-u^2)} \left[1 + \frac{u\,\arccos(-u)}{\sqrt{1-u^2}}\right], \qquad u = \rho\cos 2\theta. \tag{S90}$$

$P$ depends on $\theta$ only through $u$ and increases monotonically with $u$.

#### B. Orthogonal orientations

Setting $\theta = \pi/2$, i.e. $u = -\rho$, in Eq. (S90) and using $\arccos(\rho) = \pi - \arccos(-\rho)$, we obtain

$$P(\pi/2) = \frac{1}{\pi}\left[1 - \frac{\rho\,\arccos\rho}{\sqrt{1-\rho^2}}\right]. \tag{S91}$$

This is a monotonically decreasing function of $\rho$, from the uniform value $1/\pi$ for uncorrelated fields, $\rho = 0$, to zero for perfectly correlated fields, $\rho = 1$, where the two orientation maps coincide.

**a. Weak correlation.** For $\rho \to 0$, expanding $\arccos\rho = \pi/2 - \rho + O(\rho^3)$ and $(1-\rho^2)^{-1/2} = 1 + \rho^2/2 + O(\rho^4)$ gives

$$P(\pi/2) = \frac{1}{\pi} - \frac{\rho}{2} + \frac{\rho^2}{\pi} + O(\rho^3). \tag{S92}$$

The leading correction, $-\rho/2$, is independent of the spectrum and mirrors the increase of the peak, $P(0) = 1/\pi + \rho/2 + O(\rho^2)$.

**b. Strong correlation.** For $\rho \to 1$, we write $\rho = 1 - \epsilon$. With $\arccos(1-\epsilon) = \sqrt{2\epsilon}\left(1 + \epsilon/12 + O(\epsilon^2)\right)$ and $\sqrt{1-\rho^2} = \sqrt{2\epsilon}\left(1 - \epsilon/4 + O(\epsilon^2)\right)$, one has $\rho\arccos\rho/\sqrt{1-\rho^2} = 1 - \frac{2}{3}\epsilon + O(\epsilon^2)$, so that

$$P(\pi/2) \simeq \frac{2}{3\pi}\,(1-\rho). \tag{S93}$$

The probability of orthogonal orientations thus vanishes linearly as the two maps become identical.

**c. Comparison with a Gaussian.** A normalized Gaussian with the same half width at half maximum $\theta_h$, $\sigma = \theta_h/\sqrt{2\ln 2}$, has at $\theta = \pi/2$ the density

$$G(\pi/2) = \frac{1}{\sqrt{2\pi}\,\sigma}\,e^{-\pi^2/(8\sigma^2)} = \sqrt{\frac{\ln 2}{\pi}}\,\frac{1}{\theta_h}\,2^{-(\pi/2\theta_h)^2}. \tag{S94}$$

For $\rho \to 1$, the half width scales as $\theta_h \simeq c\sqrt{1-\rho^2}$ with $c = \frac{1}{2}\sqrt{2^{2/3}-1} \approx 0.383$ (Sec. IV B 0 c), so that

$$G(\pi/2) \simeq \frac{\sqrt{\ln 2/\pi}}{c\sqrt{1-\rho^2}} \exp\left[-\frac{\pi^2 \ln 2}{4c^2}\,\frac{1}{1-\rho^2}\right] \approx \frac{1.23}{\sqrt{1-\rho^2}}\, e^{-11.6/(1-\rho^2)}, \tag{S95}$$

which vanishes faster than any power of $1-\rho$, in contrast to the linear decay of Eq. (S93). For strongly correlated fields, $\epsilon \equiv 1-\rho^2 \to 0$, the distribution is sharply peaked around $\theta = 0$, where $u = \rho\cos 2\theta \to 1$. Expanding $\cos 2\theta \simeq 1-2\theta^2$ gives $1-u^2 \simeq \epsilon + 4\theta^2$, which is small. Since $\arccos(-u) = \pi - \arccos u$ and $\arccos u = \sqrt{1-u^2}\,[1+O(1-u^2)]$, the bracket in Eq. (S90) is dominated by its singular term,

$$1 + \frac{u\,\arccos(-u)}{\sqrt{1-u^2}} = \frac{\pi}{\sqrt{1-u^2}}\left[1 + O\left(\sqrt{1-u^2}\right)\right], \tag{S96}$$

so that, to leading order,

$$P(\theta) \simeq \frac{\epsilon}{(1-u^2)^{3/2}} \simeq \frac{\epsilon}{(\epsilon+4\theta^2)^{3/2}} = \frac{1}{\sqrt{\epsilon}}\left(1+s^2\right)^{-3/2}, \qquad s = \frac{2\theta}{\sqrt{\epsilon}}, \tag{S97}$$

Extended to the real line, Eq. (S97) is itself a normalized probability density, $\int_{-\infty}^{\infty} P\,d\theta = \frac{1}{2}\int(1+s^2)^{-3/2}ds = 1$. Equivalently, $\theta\sqrt{8/\epsilon}$ follows a Student $t$ distribution with two degrees of freedom. Its tails therefore decay algebraically, $P \propto |\theta|^{-3}$, and are much heavier than those of any Gaussian. Its half width at half maximum (**HWHM**) follows from $1+s_h^2 = 2^{2/3}$,

$$\theta_h = \tfrac{1}{2}\sqrt{2^{2/3}-1}\,\sqrt{1-\rho^2} \approx 0.383\,\sqrt{1-\rho^2} \approx 0.383\,\sqrt{2}\,\sqrt{1-\rho}. \tag{S98}$$

Since $\sqrt{\epsilon}$ is the only scale, $P(\theta)$ and a normalized Gaussian with the same half width, $\sigma = \theta_h/\sqrt{2\ln 2}$, collapse onto universal curves when $\theta$ is measured in units of $\theta_h$, and their differences are independent of $\rho$. We compare the 99th percentile $\theta_{99}$ of $|\theta|$, defined by $\Pr(|\theta| < \theta_{99}) = 0.99$. For $P$, the cumulative distribution $\Pr(|s| < a) = a/\sqrt{1+a^2}$ gives $a_{99} = 0.99/\sqrt{1-0.99^2} \approx 7.02$, hence $\theta_{99} = a_{99}\sqrt{\epsilon}/2 \approx 9.2\,\theta_h$. For the Gaussian, $\theta_{99} = 2.58\,\sigma \approx 2.2\,\theta_h$. Thus, although both distributions have the same half width, the largest 1% of orientation differences start at an angle 4.2 times larger than predicted by the Gaussian. These heavy tails reflect the algebraic decay $P \propto |\theta|^{-3}$ for $|\theta| \gg \sqrt{1-\rho^2}$, and arise from the vicinity of pinwheels, where the small field amplitude permits large orientation changes between strongly correlated layers.

### V. FIELD SYNTHESIS AND NUMERICAL PARAMETERS

For translation-invariant fields, the correlation function $C(x_1 - x_2)$ is diagonal in Fourier space and described by the power spectrum $P(k)$. In this case, a Gaussian random field can be synthesized by drawing independent standard Gaussian random numbers $u, v \sim \mathcal{N}(0, 1)$ for each Fourier mode $k$ and scaling them as

$$\Psi(k) = \sqrt{P(k)}\,(u + iv). \tag{S99}$$

If the correlation function is not diagonalizable, we use a brute-force approach. In discrete space, the correlation function $C(x_1, x_2)$ is represented as a covariance matrix

$$(\Sigma)_{mn} = C(x_1^m, x_2^n), \quad x_i = (x_i^1, x_i^2, ..., x_i^N),\ i = 1, 2. \tag{S100}$$

A Gaussian random field with the specified covariance is obtained by transforming standard Gaussian vectors $u, v \sim \mathcal{N}(0, 1)$ via

$$\Psi(x) = \sqrt{\Sigma}\,(u + iv). \tag{S101}$$

For a $d$-dimensional field with $N$ points per dimension, the computational complexity is $O(N^d \log N^d)$ for the Fourier-based method due to the FFT, whereas the brute-force approach requires $O(N^{3d})$ because of the matrix diagonalization needed to compute $\sqrt{\Sigma}$.

Orientation domains were synthesized on grids of $256 \times 256 \times (128 \cdot L_{\text{ctx}})$ pixels (length $\times$ width $\times$ depth), with an aspect ratio of $2\Lambda \times 2\Lambda \times L_{\text{ctx}}\Lambda$. The cortical depth was set to $L_{\text{ctx}} = 1.6$ and 2 for Figs. 2 and Figs. 4,5, respectively. Numerical calculations of the vortex string density (Fig. 2,4,5) were performed with periodic boundary conditions using a refined discretization of $256 \times 256 \times 512$ pixels in an aspect ratio of $2\Lambda \times 2\Lambda \times 2\Lambda$.

### VI. MINIMAL CODE EXAMPLE

The following MATLAB function generates a three-dimensional Gaussian random field with a finite-wavelength instability power spectrum in the lateral ($x$–$y$) plane and Gaussian correlations along the depth ($z$) direction.

```
function field3D_corr = gaussian_random_field_3D(Nx, Ny, Nz, L, Lz, beta, lambda)
% 3D Gaussian Random Field with XY power-law and Z Gaussian correlation
```

```
%
% Inputs:
%   Nx, Ny, Nz : grid size
%   L          : domain size (X-Y)
%   Lz         : domain size in Z
%   beta       : the parameter that controls the width of spectral density function
%   lambda     : correlation length along Z
%
% Output:
%   field3D_corr : 3D Gaussian random field (Nx x Ny x Nz)

    % --- XY frequency grid ---
    dk = 2*pi / L;
    kx = (-Nx/2:Nx/2-1) * dk;
    ky = (-Ny/2:Ny/2-1) * dk;
    [KX, KY] = meshgrid(kx, ky);
    K = sqrt(KX.^2 + KY.^2);

    % --- XY power spectrum ---
    logA = (1+beta)*gammaln((2+beta)/2) - (2+beta)*gammaln((1+beta)/2) + log(2);
    logB = 2*gammaln((2+beta)/2) - 2*gammaln((1+beta)/2);
    A = exp(logA);
    B = exp(logB);
    P_xy = A * (K.^beta) .* exp(-B * K.^2);
    P_xy(K==0) = 0;

    % --- Generate 3D white noise ---
    noise_real = randn(Nx, Ny, Nz);
    noise_imag = randn(Nx, Ny, Nz);

    % --- Apply XY spectral filter ---
    field3D = zeros(Nx, Ny, Nz);
```

```
    for iz = 1:Nz
        F = sqrt(P_xy/2) .* (noise_real(:,:,iz) + 1i*noise_imag(:,:,iz));
        field3D(:,:,iz) = ifft2(ifftshift(F));
    end

    % --- Z-direction Gaussian correlation ---
    z = linspace(0, Lz, Nz);

    Z1 = z(:);
    Z2 = z(:)';
    G = exp( -0.5 * ((Z1 - Z2).^2) / (lambda^2) );
    Sigma = G;

    % --- Matrix square root of covariance ---
    try
        Lchol = chol(Sigma, 'lower');
        S = Lchol;
    catch
        [U, D] = eig((Sigma + Sigma')/2);
        d = diag(D);
        d(d < 0) = 0;
        S = U * diag(sqrt(d)) * U';
    end

    % --- Apply correlation along z ---
    mat = reshape(field3D, Nx*Ny, Nz)';
    mat_corr = S * mat;

    field3D_corr = reshape(mat_corr', Nx, Ny, Nz);
end
```

[1] D. H. Hubel and T. N. Wiesel, Receptive fields, binocular interaction and functional architecture in the cat's visual cortex, The Journal of Physiology **160**, 106 (1962).

[2] M. Schottdorf, W. Keil, D. Coppola, L. E. White, and F. Wolf, Random Wiring, Ganglion Cell Mosaics, and the Functional Architecture of the Visual Cortex, PLOS Computational Biology **11**, e1004602 (2015).
